# Alertness Prediction from Interaction Behaviour During Prolonged Computer Use

**DOI:** 10.64898/2026.12.25.776750

**Authors:** Sai Zhang, Xinyu Bai, Frederike Beyer, Valdas Noreika

## Abstract

Alertness, the readiness to detect and respond to information, fluctuates during prolonged computer work, and its decline can eventually impair task performance. Detecting such declines from interaction behaviour, before performance suffers, could allow computers to support users without the need for physiological sensors. Following capacity theory, we characterise alertness through arousal-related readiness and the experienced workload of maintaining engagement. We analysed the SENSE-42 dataset, in which 40 participants completed two-hour desktop sessions while keyboard and mouse use, head movements, blinking, electroencephalography, electrocardiography, and respiration were recorded. Participants rated their alertness state every five minutes. The self-report composite of alertness reflected workload more closely than arousal, so a physiological index of arousal was combined with self-report to identify each participant’s relatively alert and fatigued periods. This index tracked self-reported sleepiness beyond time on task. Alertness declined most rapidly during the first hour, but individual differences exceeded this group trend. Relying only on keyboard, mouse, and webcam behaviour and personal characteristics, a model distinguished relatively fatigued from alert periods in participants whose data were not used to develop it. After calibration on each participant’s complete session, the area under the receiver operating characteristic curve was 0.82, where 0.5 is chance. Its estimates also related to a separate measure of task performance, the precision of dragging items to their targets. Longer key presses, more variable head pitch, and faster but less precise pointing accompanied both lower alertness and less precise dragging. Everyday interaction behaviour therefore carries performance-relevant information about declining alertness.

## 1. Introduction

Alertness is the readiness to detect and respond to information, which shapes how well people sustain attention and avoid errors during prolonged work [55, 63]. It arises from the interaction of arousal, executive control, sustained attention, and homeostatic sleep pressure. Attention network theory [64, 59] separates attention into an alerting network that achieves and maintains readiness, an orienting network that selects information, and an executive network that resolves conflict and controls responses. Within the alerting network, phasic alertness denotes the transient rise that follows a warning cue, such as a tone that announces an upcoming target, and tonic alertness denotes the maintained readiness a person sustains across a long task [70]. The present study concerns tonic alertness. When readiness falls, the allocation of cognitive resources becomes less efficient, and response accuracy, attentional stability, and the consistency of performance decline with it. Readiness also changes over time. In vigilance research, performance on tasks that require sustained attention declines the longer the task continues, with increasingly slower and more variable responses, missed targets, and attentional lapses [50, 78], so alertness is expected to decline during prolonged computer work. The two-process model of sleep-wake regulation attributes alertness to homeostatic sleep pressure that accumulates with time awake and to a circadian rhythm across the day, so that differences between people can arise from prior sleep, time awake, and circadian phase [6, 7].

The consequences of reduced alertness are well recognised in safety-critical occupations and have been studied most extensively in healthcare and transport. In healthcare, fatigue and reduced alertness among nurses and clinicians who work long or night shifts are associated with attentional failures, medical errors, and risks to patient safety [65, 48]. In transport, driver or pilot drowsiness can lead to fatal crashes, and fatigue contributes to aviation errors and accidents [10, 11]. Such errors rarely have a single cause, but fatigue is a recognised contributing factor alongside time pressure and workload. Driver drowsiness can therefore be detected from physiological, vehicle-based, and vision-based signals [67, 18]. Such monitoring aims to detect declining alertness before it results in an error. By contrast, alertness during ordinary computer use has received comparatively little attention, even though prolonged desktop work is widespread, and decreased alertness may also raise error rates and cause serious oversights [16].

During computer work, errors and other performance outcomes would show the consequences of declining alertness most directly, but they are observed only after they occur. During everyday computer use they are also difficult to score, because whether an action was correct depends on the task and on what the user intended to achieve. Interaction behaviour, the way users operate the keyboard and mouse and move their head and eyes while working, is in contrast available continuously. Keystroke timing, pointing movements, and head and eye movements may change as alertness declines, before errors accumulate. If such changes can be detected, a system could estimate a user’s alertness and offer support, such as suggesting a break, before performance suffers. This paper therefore studies whether alertness can be monitored and predicted unobtrusively during realistic human-computer interaction, both physically, without physiological sensors, and digitally, without access to the content of users’ work, and whether these estimates relate to task performance.

Two challenges arise when studying alertness during naturalistic human-computer interaction. The first concerns the concept of alertness itself. Alertness overlaps with several related constructs, including arousal, vigilance, sleepiness, and fatigue, which are defined and measured differently in different subfields of science [55, 2]. We propose a framework that characterises alertness during computer interaction jointly through arousal-related readiness and the experienced workload of maintaining task engagement. We interpret arousal as the activation supporting the processing capacity currently available for task engagement. This interpretation follows capacity theory, in which the processing capacity available at a given moment varies with arousal and is allocated to tasks as they demand effort [38]. Its energetic-to-sleepy range follows the account of energetic arousal [72]. Workload describes the experienced demands, effort, and strain associated with maintaining engagement [26]. Capacity is a theoretical interpretation within this framework rather than a quantity measured directly in the present study.

The proposed framework distinguishes readiness from the experienced costs of maintaining it. In compensatory control accounts, people can protect performance by investing additional effort, with increased subjective and physiological costs [29]. Accounts of mental fatigue similarly relate continued engagement to the costs and benefits of effort [5], and resource accounts of the vigilance decrement attribute the decline of performance over time to the depletion of processing resources under sustained demand [78]. Substantial workload can therefore accompany maintained readiness and performance. The framework does not require workload and arousal to change in parallel.

Alertness is expected to support performance, but not necessarily in a simple monotonic way, and arousal and effort regulation models offer complementary accounts of how the user state may be expressed in behaviour. The Yerkes-Dodson model describes an inverted U between arousal and performance that depends on task demands, with the highest mental and physical performance at a medium level of arousal [82], whereas the effort regulation account concerns how people maintain performance or reduce their performance goals as the costs of engagement change [29, 5]. While focusing on specific aspects of arousal, neither of these models specifies a relationship between behavioural performance and a multidimensional self-report of alertness that combines workload pressure and sleepiness. We therefore examine how a behavioural measure of task performance recorded during the session, the precision with which participants dragged items to their target locations, changes across levels of self-reported alertness, and describe the shape of this relation rather than test a prediction of either model. Scoring this precision requires knowing each intended target, so the measure was not used to develop the model and provides a separate test of whether behavioural estimates of alertness relate to performance.

The second challenge concerns how alertness can be measured and predicted during human-computer interaction. Alertness measurements can be broadly divided into subjective and objective methods. Subjective instruments such as the Karolinska Sleepiness Scale [69] and the NASA Task Load Index [26] are free and easy to administer, and they provide interpretable scales defined by psychological questionnaires. The Karolinska Sleepiness Scale measures sleepiness, which informs the arousal dimension of the proposed framework, whereas a single sleepiness rating does not represent experienced workload. Self-reports also present challenges. Ratings are retrospective, shaped by how the question is asked, and prone to social-desirability effects [13]. Furthermore, subjective measures depend on users’ ability to monitor their own state, which is limited. During chronic sleep restriction, cognitive deficits continued to accumulate while subjective sleepiness increased only slightly, so participants may be largely unaware of their growing impairment [76]. During simulated night shifts, people predicted their own performance impairment only moderately well, and this ability declined across the week of night shifts [19]. Under total sleep deprivation, self-monitoring was accurate for a simple vigilance task but not for a more demanding working-memory task [4]. Brief state questionnaires are also usually derived from longer psychological scales and may therefore capture only part of the space of user states.

Objective measures index alertness through physiology, and three modalities are each linked to tonic arousal. In the electroencephalogram (EEG), alpha power increases with sleepiness [39], delta and theta power rise during the drowsy state before missed targets [51, 46], and alertness can be estimated continuously from the power spectrum at few scalp sites [37]. Heart rate falls during drowsiness, so the intervals between heartbeats lengthen, and heart-rate variability shifts towards its high-frequency, parasympathetic component as drivers become drowsy [35, 67], consistent with parasympathetic dominance at sleep onset [73]. Respiration results are less consistent. Respiratory rate variability increased while drivers fought to stay awake [24], whereas respiratory rate and its variability were lower in sleep than in wakefulness [25]. Combining several signal modalities may improve the measurement of alertness. For instance, combining electroencephalography with forehead electrooculography tracked a vigilance reference based on eye closure more closely than either signal alone [86].

Subjective and objective indices of alertness partially converge. Kaida et al. [39] reported that the Karolinska sleepiness score rose with alpha-band and theta-band power and with the rate of behavioural lapses during the psychomotor vigilance task. Subjective and objective measures nevertheless diverge under different levels of fatigue [87]. Objective electroencephalographic indices of alertness are more stable but also require instrumentation that few users would tolerate at their desk [37, 3]. We therefore treat subjective and physiological measures as complementary tools for assessing alertness, whereas a system for everyday use would need to rely on unobtrusive signals.

Keyboard and mouse dynamics have long served as low-cost windows onto user state [20, 43]. Keystroke timing and linguistic features classified stress from typed emails [77], key hold times and inter-key intervals separated typing sessions by time of day, which served as the fatigue label [75], and mass-spring-damper models of mouse movement captured increased arm stiffness after a stress induction [71]. At the end of a study day, key-down times and inter-key intervals were longer and mouse velocity and acceleration lower than at its start, with time of day again serving as the fatigue label [62]. With hourly self-reports, the variance of keyboard and mouse interaction measures tracked mental fatigue more consistently than their means [61]. Stress increased typing pressure and mouse contact without changing typing speed [28], and mouse and keyboard behaviour changed with the complexity of mental arithmetic and with time pressure [47]. Webcam and eye-tracking data offer further markers. Blink parameters, eye-aspect ratio, the percentage of eye closure, and head pose are widely used markers of drowsiness [9, 32, 17, 34]. Eye movements recorded during passive video viewing detected induced mental fatigue [81], and pupil size in smartphone camera images estimated alertness measured as vigilance reaction time [74], but neither study recorded interactive desktop work. These behavioural studies are unobtrusive and low cost, but they rely on short induced states, on time of day as a proxy label, or on a small set of generic features, rather than on alertness reported repeatedly during longer and more realistic engagement with a computer.

The closest prior setting to ours is the study of Natnithikarat et al. [54]. Eighteen participants performed a simulated accounting task for about one hour after lunch and rated their sleepiness on the Karolinska Sleepiness Scale every three to eight minutes. Four features, namely key-down time, the number of delete-key presses, mouse targeting error, and mouse velocity, were used to predict the change in sleepiness from each participant’s first rating. Support vector regression reached a correlation of 0.70 with this change but only 0.36 with the raw rating. The study used one short session, four generic features, and self-report as the only label, and it did not report whether the model was tested on participants whose data were not used to develop it. Behavioural measurements have also been combined with physiological signals during computer work. The SWELL study of Koldijk et al. [44] recorded computer logging, facial expressions, body posture, and cardiac and electrodermal activity while 25 participants wrote reports under email interruptions and time pressure. All modalities together separated stressor from neutral conditions with 90% accuracy, but computer logging alone reached only 65.5% against a 61.8% majority baseline, and accuracy for participants whose data were not used to develop the model fell below that baseline. A further difficulty is that people differ markedly in their baseline behaviour, to the extent that typing rhythm and mouse dynamics can identify individual users [53, 1], which in turn is likely to increase inter-individual variance in the association between behaviour and alertness. A method tuned to predict alertness for some users may therefore fail to generalise to others. More broadly, studies of cognitive workload in human-computer interaction rely predominantly on questionnaires, especially the NASA Task Load Index, and few studies combine several measures of alertness [45].

Three gaps follow from this work. First, behavioural studies have rarely assessed user state with repeated reports during prolonged and realistic computer use, and have instead relied on short induced states, condition-level ratings, or time of day. Second, they have used a small set of generic keystroke and mouse-motion features rather than measures of how users perform concrete application-level operations. Third, behavioural models have seldom been tested on people whose data were not used to develop them, and where they were, performance fell to chance [44]. Physiological measures, in contrast, may track drowsiness accurately but are too obtrusive for everyday desktop use. Table 1 summarises which signals each representative study used. To our knowledge, no prior study covers keyboard, mouse, and webcam behaviour together with synchronised electroencephalography, electrocardiography (ECG), and respiration.

**Table 1:** Signals used for user-state sensing in representative studies and in the present work. In the present work, physiological measures help define the alertness categories together with self-report, and behavioural signals serve as alertness predictors.

| Study | Keyboard | Mouse | Webcam/Eye-tracking | EEG | ECG | Respiratory |
|---|---|---|---|---|---|---|
| Vizer et al. [77] | ✓ |  |  |  |  |  |
| Epp et al. [20] | ✓ |  |  |  |  |  |
| Kołakowska [43] | ✓ | ✓ |  |  |  |  |
| Pimenta et al. [62] | ✓ | ✓ |  |  |  |  |
| Hernandez et al. [28] | ✓ | ✓ |  |  |  |  |
| Sun et al. [71] |  | ✓ |  |  |  |  |
| Lim et al. [47] | ✓ | ✓ |  |  |  |  |
| Ulinskas et al. [75] | ✓ |  |  |  |  |  |
| Caffier et al. [9] |  |  | ✓ |  |  |  |
| Ingre et al. [32] |  |  | ✓ |  |  |  |
| Dinges and Grace [17] |  |  | ✓ |  |  |  |
| Ji et al. [34] |  |  | ✓ |  |  |  |
| Yamada and Kobayashi [81] |  |  | ✓ |  |  |  |
| Tseng et al. [74] |  |  | ✓ |  |  |  |
| Natnithikarat et al. [54] | ✓ | ✓ |  |  |  |  |
| Jung et al. [37] |  |  |  | ✓ |  |  |
| Berka et al. [3] |  |  |  | ✓ |  |  |
| Kaida et al. [39] |  |  |  | ✓ |  |  |
| Zheng and Lu [86] |  |  | ✓ | ✓ |  |  |
| Lal and Craig [46] |  |  |  | ✓ | ✓ |  |
| Patel et al. [56] |  |  |  |  | ✓ |  |
| Rowe et al. [66] |  |  |  |  | ✓ |  |
| Guede-Fernández et al. [24] |  |  |  |  |  | ✓ |
| Koldijk et al. [44] | ✓ | ✓ | ✓ |  | ✓ |  |
| This work | ✓ | ✓ | ✓ | ✓ | ✓ | ✓ |

The present study had four aims. The first was to assess momentary alertness with the proposed framework, and the second was to describe how alertness develops during prolonged computer work and how people differ in this development. The third was to test whether interaction behaviour predicts alertness, and the fourth was to identify which specific interaction behaviours mark lower alertness and whether they relate to task performance.

To address these aims, we analysed the SENSE-42 dataset [85], in which 40 participants performed routine desktop tasks for two hours while their keyboard, mouse, and webcam behaviour, electroencephalography, electrocardiography, and respiration were recorded, and rated their state every five minutes. We examined the structure of the self-reports and their agreement with a physiological index of arousal, and combined the two sources to identify each participant’s relatively alert and fatigued periods. We then described how alertness developed over the session. Finally, we developed a model that estimates alertness from interaction behaviour, including task-specific measures, and personal characteristics alone, after expressing each participant’s behaviour relative to their own baseline. The model was tested on participants whose data were not used to develop it, and its estimates were compared with the precision of drag-and-drop operations.

We tested four hypotheses, one for each aim.

H1. The self-report items separate into workload-related and arousal-related components, and an independent physiological index of arousal agrees more closely with self-reported sleepiness than with workload.

H2. In line with the vigilance decrement, alertness declines over the session, and people differ substantially in the rate and shape of this decline.

H3. Interaction behaviour predicts relatively alert and fatigued periods above chance, both within participants and for participants whose data were not used to develop the model. Because baseline behaviour differs markedly between people, prediction for the latter depends on expressing behaviour relative to each participant’s own baseline.

H4. Slower motor acts and established ocular and head markers of drowsiness accompany lower alertness, and the behaviours that accompany lower alertness, as well as the model’s estimates, accompany poorer targeting precision.

## 2. Method

### 2.1. Participants

Forty-two adults were recruited for the SENSE-42 study [85], of whom two were excluded from the present analysis, one because electrocardiography was not usable and one because the session ended early. The 40 participants analysed here were balanced by gender, with 20 women and 20 men, and had a mean age of 26.6 years (*SD* = 4.4, range 18 to 40). Participants were proficient in English and in desktop computer use, and were asked to maintain their usual intake of substances that affect alertness, such as caffeine. Data were collected between March and July 2025 at the Centre for Brain and Behaviour, Queen Mary University of London. The study was approved by the Queen Mary Ethics of Research Committee under reference PSY2025-32. All participants provided informed consent, including consent for data publication under their selected sharing preferences. Full recruitment and consent details are reported in the dataset paper [85].

### 2.2. Tasks and apparatus

Each participant completed a two-hour sequence of routine tasks inside high-fidelity replicas of two desktop operating systems in a single-group observational design [85]. Figure 1 summarises the session structure. Sessions comprised approximately 34 task blocks of about four minutes each. Within each block, the tasks followed a fixed order that balanced mouse- and keyboard-driven interaction, the toolbar appeared in a leading or a trailing position with equal probability, and the location of individual stimuli was randomised on every repetition. The tasks emulated everyday computer use, including opening and switching applications, responding to mail notifications, dragging and opening folders, shadow typing and side-by-side typing, emptying the trash bin, web browsing, and closing or minimising windows. Because every block repeated the same sequence, each five-minute window analysed below covered a broadly similar mix of tasks throughout the session. Participants chose their session start time from 11:00, 13:00, or 15:00.

**Figure 1:**
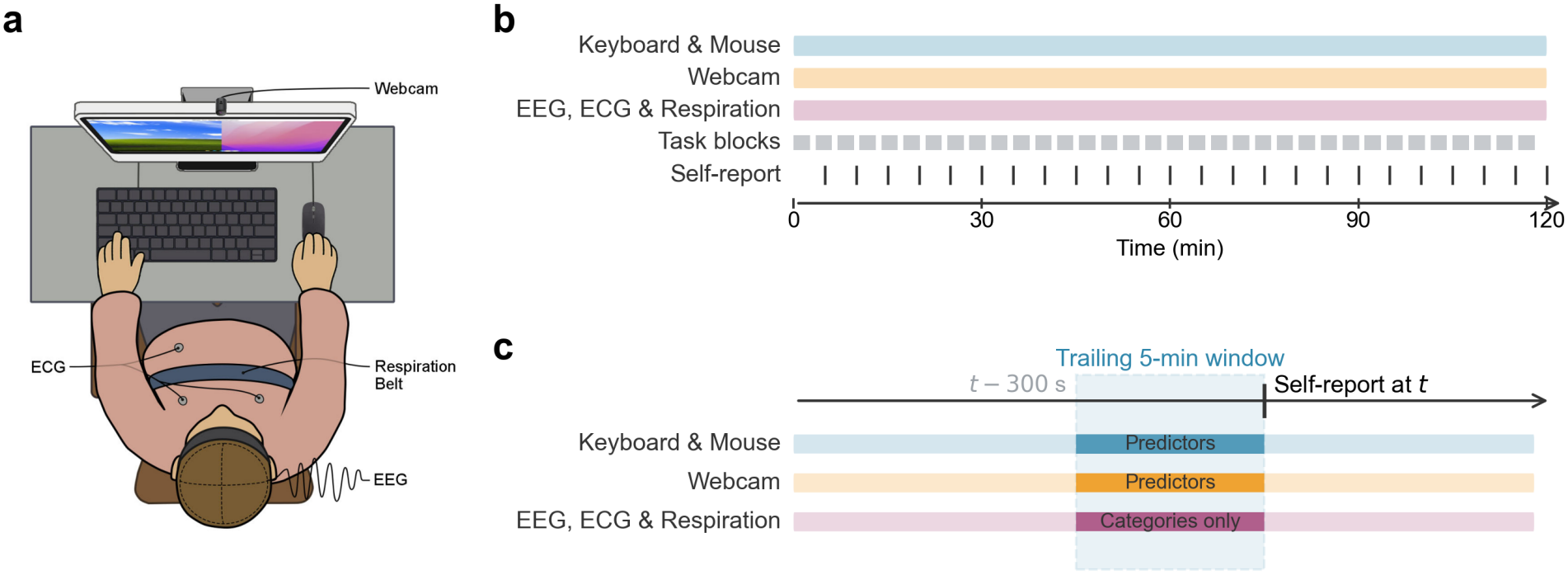
Experimental setup, session structure, and epoch construction. (a) Top view of the setup. Participants performed the tasks with a keyboard and mouse while a webcam, electroencephalography, electrocardiography, and a respiration belt recorded throughout the session. (b) Each participant completed a two-hour session of approximately 34 task blocks, with a self-report questionnaire administered every five minutes. (c) Each self-report defines one epoch. Signals in the trailing five minutes are summarised by their mean and standard deviation. Keyboard, mouse, and webcam data were analysed to extract 89 behavioural candidate predictors, which together with trait and context items form the 134 candidates. Panel (a) is adapted from the dataset paper [85].

The experiment ran in PsychoPy v2024.2.3 on a Windows 11 workstation with a 1920 × 1080 display at 144 Hz, a standard keyboard, and an optical mouse at the default cursor speed. Keyboard and mouse events were recorded on every screen frame. Sessions took place in a sound-attenuated, climate-controlled chamber with the experimenter in a separate room. Full specifications are reported in the dataset paper [85].

### 2.3. Measures

Before the session, participants completed trait questionnaires on sleep quality with the Pittsburgh Sleep Quality Index [8] and on daytime sleepiness with the Epworth Sleepiness Scale [36], along with demographic and computer-use questions. During the session, participants rated their state every five minutes on an embedded questionnaire of seven items (Table 2). Sleepiness was rated on the nine-point Karolinska Sleepiness Scale [69], on which higher values indicate greater sleepiness. Mental demand, temporal demand, performance, effort, and frustration were rated on a shortened version of the NASA Task Load Index [26] with seven-point scales. Higher values indicate greater demand, effort, and frustration, and greater success for the performance item. The physical demand item of the NASA Task Load Index was not administered. Attentiveness was rated on a seven-point scale [41], on which higher values indicate greater focus on the task.

**Table 2:**
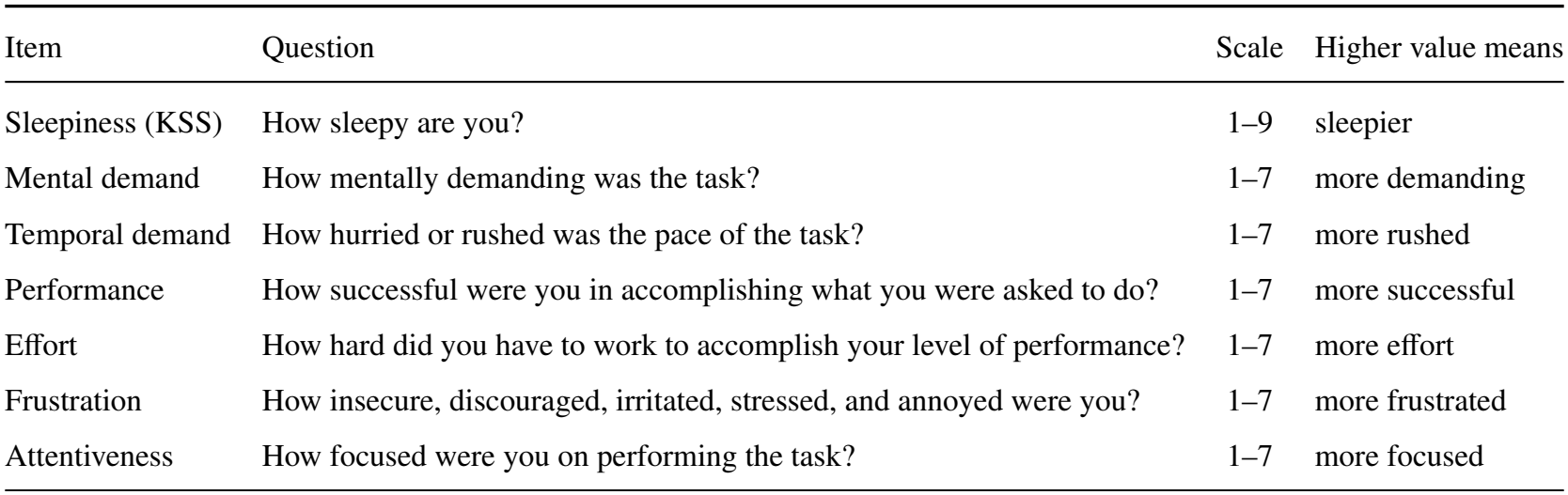
Self-report items administered every five minutes. KSS denotes the Karolinska Sleepiness Scale. The five middle items are taken from the NASA Task Load Index. Items were presented in a randomised order at each questionnaire.

Electroencephalography was recorded with a 32-electrode BioSemi ActiveTwo system at 1024 Hz. In addition, three-lead electrocardiography was recorded on the auxiliary channels of the same system, and respiration was monitored with a chest belt at 32 Hz [85]. Webcam video was recorded at 1280 × 720 resolution and 50 frames per second, one file per task block. This arrangement supported block-level behavioural measures rather than fine-grained gaze estimation or pupillometry, so we derived only head-pose, blink, and look-down measures from it.

We aligned predictors to each self-report using a trailing five-minute window. For a rating at time *t*, behavioural and physiological samples in the interval from *t* − 300 seconds to *t* seconds were summarised by their mean and standard deviation, following the dataset extraction scripts [85]. Each such window is called an epoch.

Two epoch counts follow from this design and both are used below. Every participant completed at least 25 self-report epochs, giving 1027 epochs across the 40 analysed participants. Complete-case filtering retained 903 epochs, or 87.9%, and discarded 124. In 104 epochs from 31 participants, at most 11 per participant, the trailing window did not contain every task of the block sequence, most often folder dragging, mail notifications, or shadow typing, so the predictors computed from the missing task were unavailable. These windows contained longer pauses in task activity than the retained windows, with a median longest pause of 34 seconds against 17 seconds, which suggests that slower progress or brief pauses moved a task outside the window. The webcam failed during part of one participant’s session, which removed a further 14 epochs, and gaps in the electrocardiography, respiration, or webcam recordings removed 6. Among the discarded epochs, lower-alertness epochs formed 60.6% of the classified extremes, with a participant-level bootstrap 95% CI of 46.5% to 72.3%. This descriptive check does not indicate a clear relation between exclusion and the subjective state of alertness, although its precision is limited.

### 2.4. Defining alertness

Alertness was assessed from the self-reports together with a physiological index of arousal. We use self-reported alertness for the subjective composite *S* , sleepiness rating for the Karolinska rating, alertness category for the binary outcome, and alertness index for the continuous outcome. All continuous alertness measures are oriented so that higher values denote greater alertness, and we refer to the low end of the study’s alertness scale as the fatigued state.

#### 2.4.1. Self-reported alertness

Before forming a composite score of alertness, we examined whether the covariance among the seven self-report items was consistent with the proposed distinction between workload and arousal. This analysis described the administered questionnaire rather than establishing the dimensionality of alertness as a general construct. The within-person correlation matrix was suitable for dimensional reduction, with a Kaiser-Meyer-Olkin measure [40] of 0.71 overall and 0.65 within person, and a significant Bartlett test at *p < .*001. Because repeated measures combine between-person trait variance with within-person state variance, we focused on the latter by decomposing the within-person covariance [15]. Each item was centred within participant and then standardised across the centred observations. We applied principal component analysis to the resulting correlation matrix and used orthogonal varimax rotation for the retained loadings. The number of components was chosen by Horn’s parallel analysis [30], which retains a component only when its eigenvalue exceeds the corresponding eigenvalue obtained from random data of the same size. The resulting structure is reported in Section 3.1.

The composite was formed from six of the seven items. The attentiveness item, the single rating of focus on the task in Table 2, was excluded for three reasons. First, the attentiveness scale is not part of an established instrument, so the composite was restricted to items from the NASA Task Load Index and the Karolinska Sleepiness Scale. Second, participants rated attentiveness under an instruction to remain attentive throughout the session, so the rating may partly reflect compliance with that instruction rather than spontaneous variation in user state. Finally, retaining attentiveness would have changed the composite little (Supplementary Section S1).

We summarised the six items with a single unit-weighted subjective alertness composite *S* (Equation 1), formed from the raw ratings. The workload items, except for performance, and the sleepiness rating enter with a negative sign so that a higher *S* corresponds to greater alertness on the study’s subjective scale.

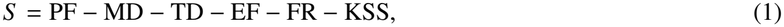

where MD, TD, EF, FR, and PF denote the mental demand, temporal demand, effort, frustration, and performance items, and KSS denotes the Karolinska Sleepiness Scale rating. The composite had a Cronbach alpha [14] of 0.73 and a McDonald omega [52] of 0.76. It provides a practical summary of the measured state rather than a complete representation of the two dimensions, and unit weighting is a measurement choice rather than a claim that workload and arousal have equal theoretical importance. Because five of the six items come from the NASA Task Load Index and only one rates sleepiness, the composite was expected to represent workload more closely than arousal. The five NASA Task Load Index items also form the workload score, MD + TD + EF + FR − PF, on which higher values indicate greater load, so that *S* equals the negative sum of the workload score and the sleepiness rating. A physiological index provided a separate measure of arousal.

#### 2.4.2. Physiological index of arousal

The physiological index combined one electroencephalographic, two cardiac, and four respiratory measures, each linked to tonic arousal as reviewed in the Introduction. Higher alpha power, longer and more variable inter-beat intervals, and longer and more variable breaths were treated as indicating lower arousal. The directions for the variability measures rest on less consistent and more indirect evidence, so we also examined the alternative in which the four standard-deviation measures were reversed.

Electroencephalographic recordings were preprocessed with Automagic [58] following the dataset pipeline [85], including artefact rejection, channel interpolation, and average referencing. Absolute power from 8 to 14 Hz was estimated with Welch’s method [79] for each task block, averaged across the 32 electrodes on a logarithmic scale, and averaged over the trailing window. R–R intervals, the intervals between successive heartbeats, were extracted from the lead II electrocardiogram with MNE-Python [23], retaining beats between 50 and 220 beats per minute, and summarised by their mean and standard deviation. Inhalation and exhalation durations from RespInPeace [80] were summarised in the same way.

To obtain a single index from these heterogeneous signals, each of the seven measures was scaled within participant using its median and interquartile range. The scaled measures were averaged with equal weight into the physiological arousal index, which was oriented so that higher values indicate higher arousal. Reversing the four standard-deviation measures, or additionally weighting the three modalities equally, assigned an alertness category to fewer epochs, 349 and 333 of 903 rather than 395. Their effect on prediction is reported in Supplementary Section S2. The physiological index contributed only to defining the alertness categories that the model learned to predict. It was never an input to the model, which used only behaviour and personal characteristics.

#### 2.4.3. Alertness categories and alertness index

The binary categorisation of alertness into alert and fatigued epochs combines a subjective voter based on the composite *S* with a physiological voter based on the arousal index. Because the subjective composite represents workload more closely than arousal, alignment between the two voters determines which epochs receive a binary category. Figure 2 traces this chain alongside the rest of the analysis.

**Figure 2:**
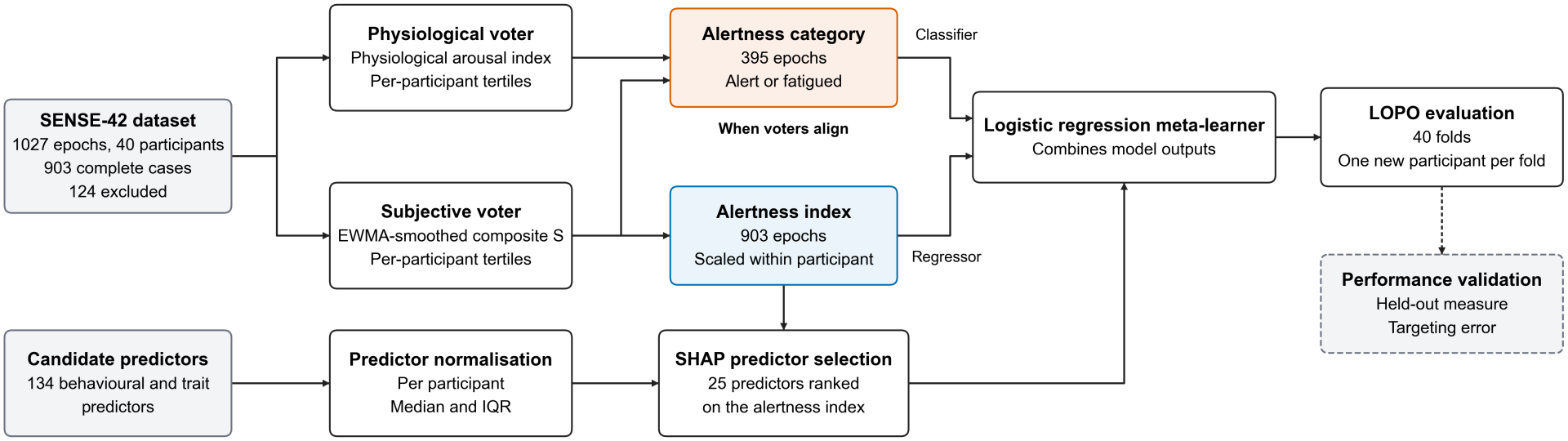
Construction of the alertness outcomes, behavioural prediction, and held-out performance validation. The SENSE-42 dataset contributes 1027 epochs from 40 participants, of which 903 are complete cases. The physiological voter and the EWMA-smoothed subjective voter assign an alertness category to 395 epochs on which the voters are aligned. The continuous alertness index is scaled within participant and remains available for all complete-case epochs. Behavioural and trait predictors are normalised within participant. The alertness index guides the selection of 25 predictors by their SHAP (SHapley Additive exPlanations) values and trains the regressor, while the alertness category trains the classifier. The classifier and regressor outputs enter a logistic regression meta-learner. Leave-one-participant-out (LOPO) predictions are evaluated against the alertness outcomes and against a drag-and-drop targeting-error measure that was excluded from the predictors and from the construction of the outcomes.

Because tonic alertness changes slowly relative to the five-minute interval, single ratings carry short-term response variation near a binary cut. Within each session, we therefore smoothed the subjective composite before thresholding with an exponentially weighted moving average (EWMA) with smoothing factor *α* = 0.6 [31], which weights the current rating at 0.6 and the preceding history at 0.4, and gives an effective memory of about ten minutes. The physiological index was not smoothed, because it already averages continuously sampled signals over five minutes.

We then formed the two binary voters for each epoch. Each voter came from a per-participant percentile split, in which the most alert tertile mapped to the alert class, the least alert tertile mapped to the fatigued class, and the middle band abstained. The first was the subjective voter based on the EWMA-smoothed composite. The second was the physiological voter based on the arousal index defined in Section 2.4.2. The boundaries were inclusive, so an epoch at a tertile boundary was assigned to the corresponding extreme class. Because the smoothed composite and the physiological index take many distinct values, each voter indicated a class for 68% of epochs, close to the nominal two thirds. An epoch received an alertness category when the two voters were aligned, that is, when both indicated the same class of alertness or when one indicated a class and the other abstained. This two-voter rule kept the epochs on which the voters were aligned and set aside the epochs on which they conflicted, at the cost of reduced data. Disagreement may reflect measurement variation or a meaningful divergence between experienced workload and arousal-related readiness. Uncategorised epochs are therefore not assigned a single psychological interpretation. They were treated as neither alert nor fatigued and did not enter the training or the main evaluation of the classifier, but they kept their alertness index value, which the regression head used (Section 2.5.2).

In parallel we built a continuous alertness index. For each participant we rescaled the smoothed subjective composite linearly onto the unit interval, so that their least alert epoch takes the value 0 and their most alert epoch takes the value 1. Both outcomes are defined relative to each participant’s own session, so they indicate whether an epoch was more or less alert than usual for that participant rather than whether one participant was more alert than another. The alertness category is the primary outcome, because the aim is to identify relatively fatigued periods. It requires alignment with physiology but covers fewer than half of the epochs. The alertness index relies on self-report alone but is defined for every epoch at which the composite exists, including those without a category. It therefore served as an auxiliary outcome that guided predictor selection and supported the classifier (Section 2.5.2).

### 2.5. Predictors and predictive model

#### 2.5.1. Alertness predictors and per-user normalisation

The predictors were restricted to signals that a deployed system could record without physiological sensors. The seven physiological measures were therefore excluded as predictors, and including them would also have been circular, because they contribute to the alertness categories. Table 3 groups the 134 candidate predictors. The largest group is keyboard and mouse interaction, with 78 metrics covering task durations, distances, navigation speed and efficiency, and click and typing dynamics, summarised by mean and standard deviation over the trailing window. The remaining groups cover trait and habit questionnaires, webcam behaviour such as head-pose variation and movement and blink and look-down counts, and contextual variables. Supplementary Table S2 lists all 134 candidate predictors.

**Table 3:** Predictor universe. Window mean and standard deviation (SD) are counted separately.

| Group | # | Representative predictors |
|---|---|---|
| Mouse interaction | 58 | double-click duration and distance, drag and open durations, navigation speed |
| Keyboard interaction | 20 | key-press duration, typing speed and error and efficiency, space-key timing |
| Webcam behaviour | 7 | head pitch, yaw, and roll variation, head movement, blink and look-down count |
| Sleep and sleepiness traits | 25 | Pittsburgh and Epworth items and totals |
| Computer-use habits | 8 | keyboard-use frequency, daily computer hours, system familiarity |
| Demographics and traits | 6 | age, gender, education, occupation, ethnicity, languages |
| Context and engagement | 6 | testing time and order, temperature, handedness, vision correction |
| Engineered behavioural | 4 | head pitch by yaw variation, total head movement, blink to look-down ratio, combined blink and look-down count |
| Total candidate predictors | 134 |  |

The targeting-error measures of the drag-and-drop tasks were also excluded from the predictors. They record the distance between where an item was dropped and where it should have gone, and they were kept apart so that they could serve as a separate task-performance criterion in Section 3.4. Scoring them requires knowing the intended target. Some candidate predictors share this property. Typing errors and unintended clicks are scored against the input that the task required, which the protocol defined here but which a system in everyday use would have to infer. None of these measures was among the 25 predictors of the main model, although open-folder unintended clicks entered the fold-wise selection described in Supplementary Section S4.

To remove between-person differences in interaction speed and typing style, which would confound the within-person state signal, we planned per-participant normalisation from the outset. Each numeric predictor was transformed as (*x* − median)*/*IQR using the participant-specific median and interquartile range, with a stable IQR floor estimated from all participants’ unlabelled predictor values to avoid amplifying near-constant predictors. Categorical trait predictors were one-hot encoded and not normalised. Numeric person-level variables, such as age, are constant within a participant and carry no information after this normalisation, so all personal characteristics that entered the model were categorical. For each left-out participant, the participant-specific median and interquartile range were estimated from their complete session without using its self-reports. The cross-participant evaluation therefore assumes that a representative observation period is available before prediction, while all model parameters remain fitted only on the other participants. Normalising by each participant’s own baseline is an established way to reduce differences between people in behavioural and physiological sensing [60, 27, 33].

We also added four derived webcam predictors. Head pitch by yaw variation, the product of the within-block standard deviations of the two head angles, indexes overall head instability. Total head movement sums translation across axes, the ratio of blinks to look-down events separates rapid ocular events from sustained downward gaze, and the fourth predictor combines blink and look-down counts.

To keep the model interpretable and to reduce the risk of overfitting, we kept the 25 predictors that contributed most to a gradient boosted regressor [42] fitted to the alertness index, which tracks gradual change across the full range of the state. Contribution was measured by the mean absolute SHAP (SHapley Additive exPlanations) value [49]. A SHAP value is the signed contribution of one predictor to one prediction, so its mean absolute value measures how strongly the predictor moves the model irrespective of direction. The SHAP values of each categorical predictor were summed over its one-hot columns, and the direction of each selected predictor’s relationship with alertness was examined separately. Twenty-five predictors kept the set compact while the selection remained stable across cross-validation folds (Supplementary Section S4).

#### 2.5.2. Predictive model

The model predicted the alertness category. Because fewer than half of the epochs have a category, a second model head used the continuous alertness index, which is available for every epoch and changes gradually, to support the classifier. The first head was a gradient boosted classifier trained on the alertness category. Each categorised epoch was weighted 1.0 when both voters indicated the same class and 0.7 when one voter indicated a class and the other abstained. The second head was a gradient boosted regressor trained on the alertness index, which learns a smoother decision surface and uses the additional epochs that lack an alertness category. A logistic regression meta-learner [57] combined the two head outputs with the five most informative raw predictors, and it was trained on out-of-fold head predictions to avoid leakage. The within-participant analysis has far less data per fold, since a single participant contributes at most 26 epochs, about half of them categorised, and a meta-learner trained on so few out-of-fold predictions is unstable. Therefore, we averaged the two heads with equal weight. That analysis also requires each participant to have at least six categorised epochs and at least two in the minority class, so that stratified folds can be formed. Thirty-two participants met this criterion, whereas all 40 entered the cross-participant analysis. Tree ensembles suit the mixed numeric and categorical predictor space and the modest sample size [22]. All hyperparameters were fixed in advance, with 500 trees, a learning rate of 0.025, and 9 leaves, without further tuning on test participants.

### 2.6. Analysis

#### 2.6.1. Assessing alertness (H1)

Besides the dimensional analysis in Section 2.4.1, we tested whether the physiological index converged with each self-report dimension. Agreement was assessed with Cohen’s kappa [12] between the tertile-split physiological arousal index and the tertile-split EWMA-smoothed workload score and sleepiness rating. The null distribution was obtained by circularly shifting each series within participant by a random offset 1000 times, which preserves the autocorrelation of each series but removes its alignment with the others. Because workload, sleepiness, and physiology may all change with time on task, the same test was repeated after removing each participant’s linear and quadratic time trend from the three continuous signals, so that agreement could be assessed beyond a shared trend.

#### 2.6.2. Development of alertness and individual differences (H2)

The development of alertness was analysed on the complete questionnaire series. A linear mixed-effects model of the subjective composite *S* on time on task, expressed in units of 50 minutes, that is, ten five-minute epochs, included a random intercept and a random slope by participant, and a quadratic term was tested with a likelihood-ratio test. The intraclass correlation was taken from a model with a random intercept only. For each participant, five trajectory measures were computed from the EWMA-smoothed composite standardised within person, namely the linear and quadratic trend, the amplitude, the mean squared successive difference, and the lag-one autocorrelation. The linear trend is referred to as the drift rate. Participants were clustered on these standardised measures with *k*-means for *k* from 2 to 5, the number of clusters was chosen by the silhouette criterion, and the stability of the solution was assessed with the adjusted Rand index over 200 bootstrap resamples. Because EWMA smoothing increases autocorrelation and attenuates short-term volatility, these measures describe the smoothed trajectory. The same measures were computed from the physiological arousal index, and its drift rate and two-cluster solution were compared with those from self-report.

#### 2.6.3. Predicting alertness (H3)

We evaluated the model under two cross-validation schemes. The within-participant scheme used up to five stratified folds inside each person, reducing the number of folds when the minority-class count required it, and measured how well alertness is tracked for a participant whose other epochs were used for training. Folds were shuffled with random seed 42, which was also used for stochastic model components. The cross-participant scheme left out one participant at a time, trained on the others, and predicted the left-out participant. This measures transfer to a held-out participant after unsupervised calibration on their complete session. Throughout, the cross-participant results used the stacked model and the within-participant results used the two-head average. The fatigued class was treated as the positive class. We report precision, recall, and *F*_1_, their harmonic mean, at the default threshold of 0.50 and at a single tuned threshold, together with the area under the precision-recall curve (PR-AUC) against its no-skill baseline, which is more informative than the receiver operating characteristic curve when class balance shifts [68]. To confirm that transfer did not depend on the held-out participant influencing which predictors were selected, we repeated predictor selection inside every training fold.

Uncertainty in performance was quantified with a participant-level percentile bootstrap applied to the out-of-fold predictions, without refitting the model. For each reported setting, participants were resampled with replacement 10,000 times, with all epochs from each sampled participant retained. The 2.5th and 97.5th percentiles of the resulting metric distribution defined the 95% confidence interval.

#### 2.6.4. Behavioural markers of alertness and task performance (H4)

The most reliable behavioural predictors were identified by their mean absolute SHAP value in the selection model. Their direction and strength were described by within-person correlations with the alertness index and with targeting accuracy, after centring both variables on the participant mean, with 95% intervals from 2000 participant-level bootstrap resamples. The Benjamini–Hochberg procedure controlled the false discovery rate across the 16 behavioural-predictor associations with targeting error. Associations with the alertness index were used descriptively to establish direction because the predictors had been selected using that index.

The model’s estimates were validated against the held-out targeting-error measure. For this comparison, targeting error was averaged across the drag-and-drop error measures and categorised within each participant at the same tertile cuts as the voters, with the least precise tertile treated as the counterpart of the fatigued class. The cross-participant predictions were then scored against this category. The shape of the alertness-performance association was examined in an exploratory analysis. Targeting error and the alertness index were standardised within participant across the 903 complete-case epochs. We fitted a linear mixed-effects model of targeting error on the alertness index with a random intercept by participant, added a quadratic term, and compared the two models with a likelihood-ratio test.

#### 2.6.5. Robustness and exploratory analyses

The planned per-participant normalisation was compared with global normalisation and with no normalisation, using a paired Wilcoxon signed-rank test on per-participant classification accuracy, the proportion of a participant’s categorised epochs classified correctly. To assess what the physiological voter added, the alertness category was replaced with a conventional self-report category, a per-participant tertile cut on the unsmoothed subjective composite without physiology. Categorised and uncategorised epochs were also compared using per-participant median splits of the unsmoothed subjective composite and of targeting error, which categorise every epoch. The supplementary material reports a sensitivity analysis over the percentile cut that defines the voters. As a reference for the behavioural predictions, we also evaluated time on task, measured from the first questionnaire of the session, as a single predictor of the alertness category and of the targeting-error category, using the area under the receiver operating characteristic curve.

An exploratory analysis compared prediction performance between the two trajectory types. Epoch-level metrics pooled the stacked leave-one-participant-out predictions within each type. Participant *F*_1_ scores, for participants with at least four categorised epochs including both classes, were compared between types with a Mann–Whitney test and Cliff’s delta, and were related across participants to trajectory volatility, the mean squared successive difference, and to the number of transitions between states with Spearman correlations. Temporal tracking was assessed as each participant’s Spearman correlation between the predicted probability of the alert class and the alertness index, compared between types with Welch’s *t* test after Fisher’s *z* transformation. These four tests formed one family for Benjamini–Hochberg adjustment. Detection of transitions was described by comparing predicted and observed changes between consecutive categorised epochs. The trajectory type entered model training only in one additional analysis that added it as a predictor. The types were also compared on the participant means of the selected behavioural predictors and on their within-person correlations with the alertness index, with each family adjusted separately.

Analyses were carried out in Python 3.10.4. Gradient-boosted models used LightGBM 4.6.0 [42]. Cross-validation, the logistic regression meta-learner, and the classification metrics used scikit-learn 1.1.3 [57]. Predictor attributions used shap 0.49.1 [49]. Mixed-effects models, parallel analysis, clustering, and the non-parametric tests used statsmodels 0.14.6, scikit-learn 1.1.3, and SciPy 1.13.1. Electrophysiological preprocessing used MNE-Python 1.12.1 [23] and RespInPeace [80]. Claude was used to write part of the analysis and figure code, which the authors reviewed.

## 3. Results

### 3.1. Assessing alertness (H1)

Parallel analysis retained two within-person components of the seven administered items. The first explained 33% of within-person variance and the second explained 17%, with the remaining components below the level expected from random data (Figure 3a). The pairwise correlations and rotated loadings are given in Table 4. The first component is defined by mental demand, temporal demand, effort, and frustration, all loading above 0.55, and is characterised as a workload-related component. The second is defined by attentiveness at −0.84 and sleepiness at 0.64, with performance loading more weakly at −0.42, and is characterised as an arousal-related component, whose poles are being alert and attentive at one end and sleepy at the other. The components provide related but distinguishable summaries of the questionnaire, with the corresponding subscores correlating at *r* = 0.35. Without attentiveness, the first component was nearly unchanged at 35% of within-person variance, and the second component had an eigenvalue of 1.02, just below the level retained by parallel analysis. The two dimensions of the seven-item questionnaire are therefore less clearly separated among the six items that form the composite. With both components oriented towards greater alertness, the composite *S* correlated with the workload component at *r* = .81 and with the arousal component at *r* = .54 (Figure 3b, c), so it represents workload more closely than arousal. Weighting the sleepiness item more heavily traded one dimension for the other (Supplementary Section S1).

**Figure 3:**
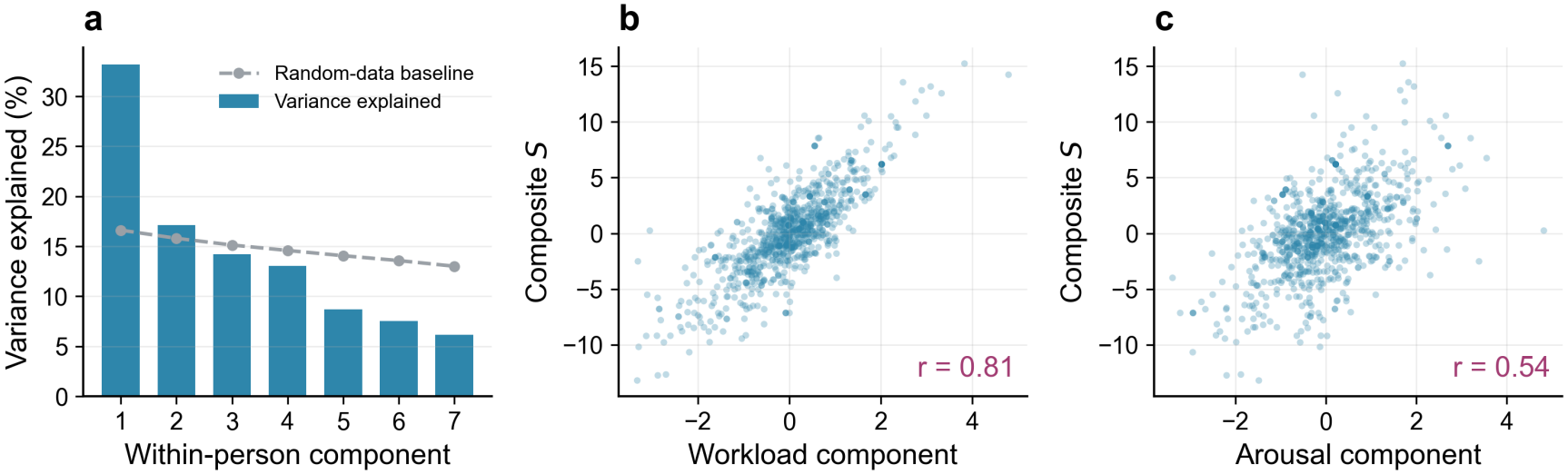
The seven administered self-report items yielded workload-related and arousal-related components, and the composite represents the first more closely than the second. (a) Variance explained by each within-person principal component, against the baseline expected from random data of the same size. (b, c) The unit-weighted composite *S* of Equation 1, centred within participant, plotted against the rotated workload component (b) and arousal component (c), each oriented towards greater alertness.

**Table 4:**
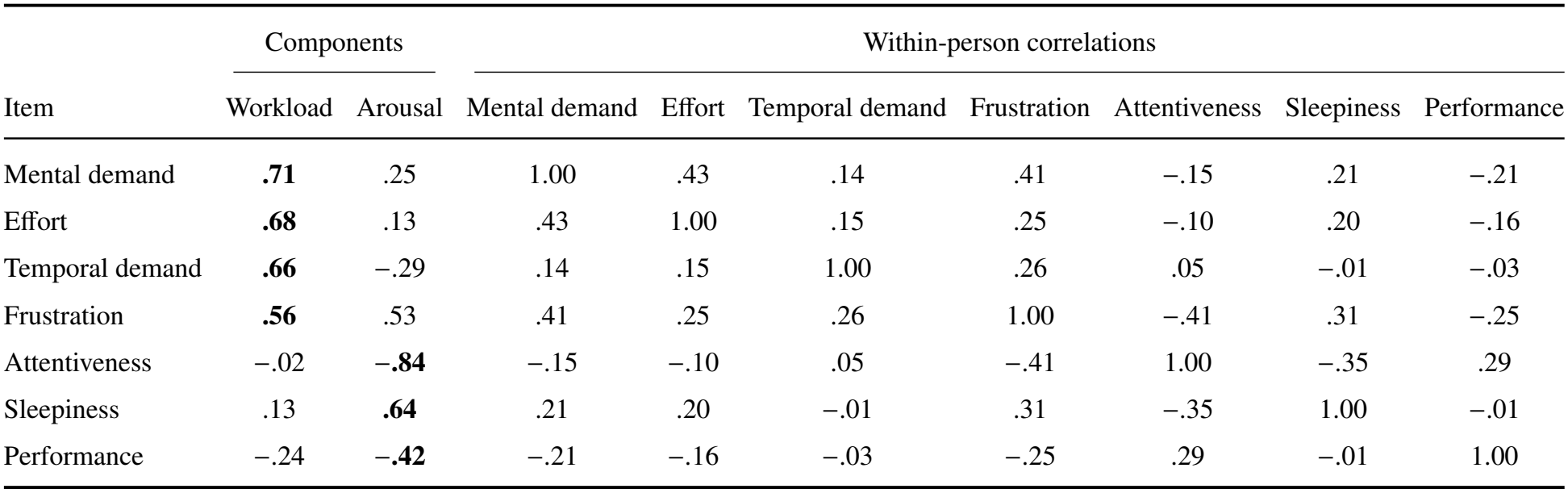
Rotated component loadings and within-person correlations for the seven self-report measures. Loadings that define each component are shown in bold. The loadings are shown as estimated, so positive values on the workload component indicate greater load and positive values on the arousal component indicate greater sleepiness.

Of 903 epochs, the two-voter rule assigned an alertness category to 395, or 44%, and the categorised set was balanced, with 52.2% of epochs assigned to the fatigued class. The remaining 508 epochs were left uncategorised, including all 140 epochs on which the two voters indicated opposite classes. Coverage varied across people, with a median of 0.48 and a range of 0.12 to 0.68, and no participant was left without categorised epochs. To identify what physiology added, the alertness categories were compared with the conventional self-report category defined in Section 2.6.5. This cut categorised 743 epochs, or 82%, rather than two thirds. The raw ratings take few distinct values, so 272 epochs lay exactly at a tertile boundary and were assigned to an extreme class. Of the 395 epochs with an alertness category, 359 were also categorised by this conventional cut, and the two schemes assigned the same class to 97.8% of them, with a Cohen’s kappa of 0.96. The remaining 36 fell in the middle band of the conventional cut. Conversely, 384 epochs categorised by the conventional cut received no alertness category, and on 177 of them the physiological index indicated the opposite class. The alertness category is therefore closely related to the conventional category rather than a different construct. Requiring alignment with physiology mainly withheld a category rather than changing the class that self-report indicated.

Physiology agreed with self-report beyond chance. Split at the same per-participant tertiles, the physiological arousal index agreed with the workload score at a Cohen’s kappa of 0.285 and with the sleepiness rating at 0.328. Under the circular-shift null, both kappas were centred on zero and the two-voter rule categorised 30.3% of epochs, 95% interval [26.5, 34.7]. The observed kappas and the observed coverage of 43.7% all exceeded this null at *p* = .001. After each participant’s time trend was removed from the three signals, the physiological index still agreed with the sleepiness rating, *κ* = 0.143, *p* = .004, whereas residual agreement with the workload score was not reliable, *κ* = 0.035, *p* = .26. The two-voter rule still categorised more epochs than chance, 33.9% against 30.1%, 95% interval [26.8, 33.4], *p* = .013. The physiological index therefore captured fluctuations in self-reported sleepiness that were not explained by time on task, although this agreement was modest. The two-voter rule thus adds a physiological reading of arousal to a subjective composite dominated by workload, at the cost of categorising fewer than half of the epochs.

### 3.2. Development of alertness and individual differences (H2)

Self-reported alertness declined over the session, most rapidly during the first hour, but individual differences exceeded this group trend and formed two descriptive trajectory types. These analyses use the complete questionnaire series of 1027 epochs unless stated otherwise.

The decline was visible in absolute as well as relative terms (Figure 4). A sleepiness rating of 7 or above, the conventional threshold for sleepiness, occurred in 379 of 1027 epochs, or 36.9%, and was reached by 33 of the 40 participants. The median rating rose from 3.83 across the first three epochs to 5.67 across the last three, a reliable increase by a paired Wilcoxon signed-rank test, *W* = 156.0, *p* = .005. The median time to the first epoch assigned to the fatigued class was nine epochs, or about 45 minutes. In the mixed-effects model, *S* fell by 1.97 points per 50 minutes, *SE* = 0.43, *z* = −4.59, *p < .*001. Adding a quadratic term improved the fit, *χ*^2^(1) = 27.86, *p < .*001, with a positive coefficient of 1.00, *z* = 5.32, *p < .*001, so the decline decelerated rather than continuing steadily. The mean composite fell by about 4.0 points between the first and the thirteenth epoch and then flattened, so alertness changed most rapidly during the first hour.

**Figure 4:**
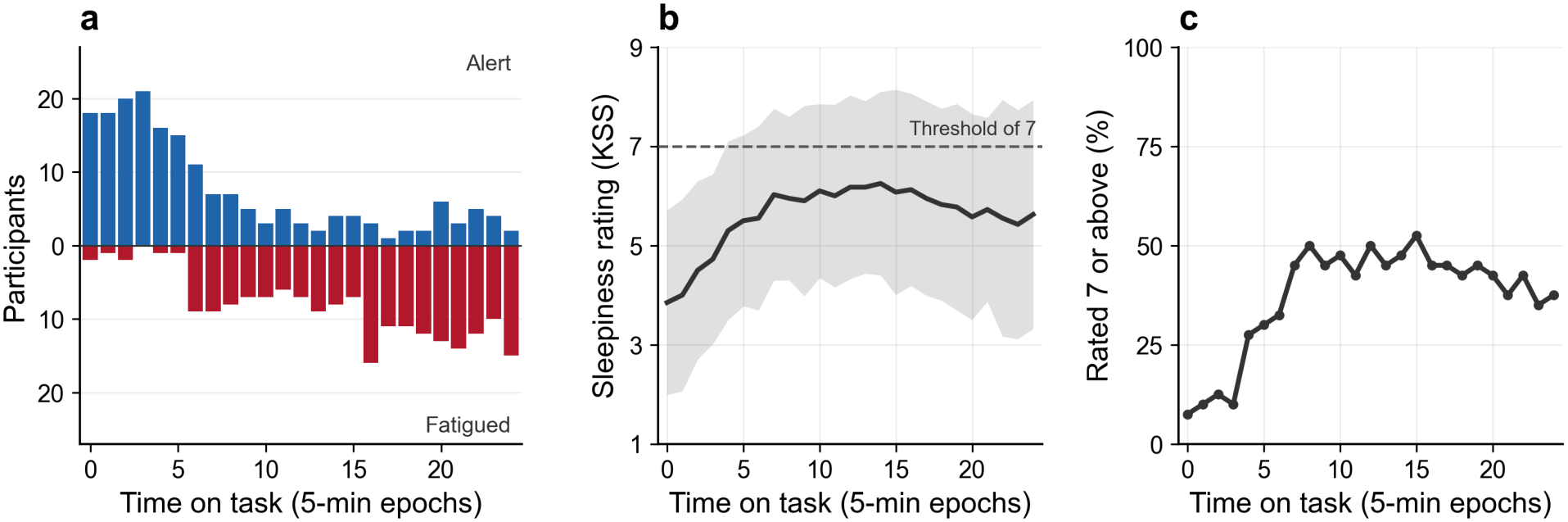
Development of alertness over the first 25 self-report epochs, which every participant completed. (a) Number of participants whose epoch was categorised as alert, above zero, or as fatigued, below zero, under the two-voter rule (Section 2.4.3). The remaining epochs were uncategorised or were removed by complete-case filtering (Section 2.3). (b) Mean Karolinska sleepiness rating across participants, with one standard deviation either side as the band, where higher ratings indicate greater sleepiness. The dashed line marks the conventional threshold for sleepiness of 7. (c) Percentage of participants who rated their sleepiness at 7 or above.

Individual differences dominate this group trend. The intraclass correlation of the composite was 0.648, so roughly two thirds of the variance in the momentary composite lies between people. The standard deviation of the random slope was 2.60 points per 50 minutes, which is 1.32 times the average slope. The spread in how quickly alertness declines is therefore larger than the average rate of decline, and no single trajectory describes the sample.

Clustering participants on the shape of their alertness trajectories recovers two types (Figure 5). The silhouette criterion selected two clusters, and the assignment was stable under bootstrap resampling, with a mean adjusted Rand index of 0.796 against the full-sample solution. The larger cluster, comprising 28 participants, shows a slow and steady decline of alertness with large amplitude, high autocorrelation of 0.898, and a median of one transition between states. We call this the gradual-decline type. The smaller cluster, comprising 12 participants, shows no net drift, smaller amplitude, a much higher mean squared successive difference of 0.814, an autocorrelation of 0.572, and a median of five transitions. We call this the fluctuating type. The silhouette did not favour a three-cluster solution, and no separate non-changing cluster emerged.

**Figure 5:**
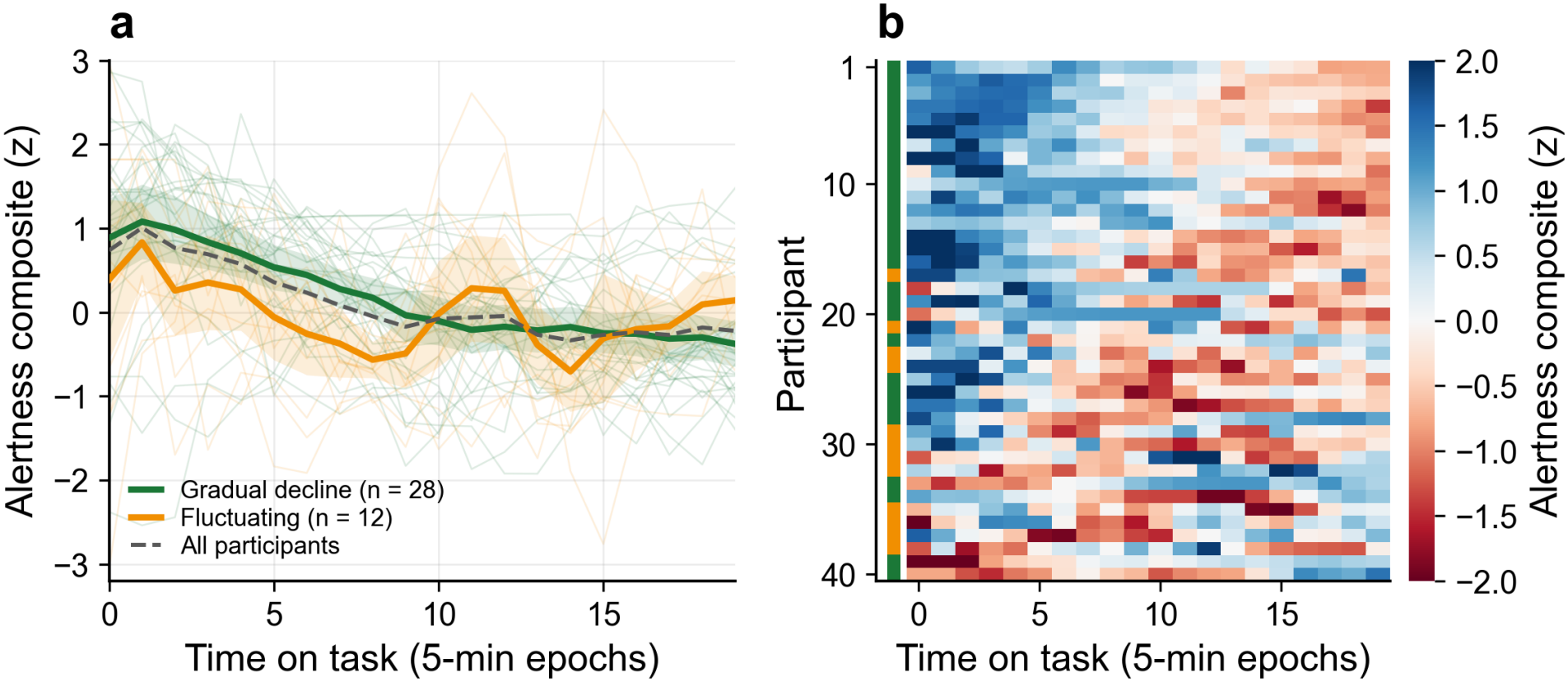
Individual differences in the development of alertness. (a) Within-person standardised self-reported alertness for all 40 participants over the first 20 self-report epochs. Individual series are tinted by their trajectory type, type means are shown in bold with 95% confidence bands, and the dashed line gives the mean across all participants. (b) The same data as a heat map, one row per participant. Rows are ordered by drift rate, from the steepest decline in alertness at the top to the steepest rise at the bottom, and the left-hand bar indicates the trajectory type. Higher values denote greater alertness.

The physiological index converged modestly with self-report on the drift rate but not on the assignment of participants to the two types. The drift rate computed from the physiological index alone correlated with the drift rate computed from self-report at *r* = 0.351, *p* = .026, across the 40 participants. Clustering the physiological index into two types with the same measures and settings agreed with the self-report types for 70% of participants, *κ* = 0.21, Fisher’s exact *p* = .21, which is not reliably above chance. We therefore treat the drift rate as the finding that physiology supports, and the two-type description as a summary of variation in the trajectories rather than as evidence for discrete subpopulations. None of the available trait and contextual variables predicted the drift rate reliably at this sample size. Habitual sleep timing, a proxy for chronotype, was only weakly related to it, *r* = 0.227, *p* = .158.

Supplementary Figure S1 separates the composite into its sources. In both types, the sleepiness rating rose and the physiological arousal index fell, mainly during the first 30 to 40 minutes. The workload score rose steadily in the gradual-decline type, whereas in the fluctuating type it varied without a clear trend. Because each five-minute window covered a broadly similar mix of tasks throughout the session, these differences do not reflect a change in task type.

### 3.3. Predicting alertness from interaction behaviour (H3)

Interaction behaviour predicted alert and fatigued periods both within participants and for participants whose data were not used to train the model (Table 5). Within participants, the model achieved an *F*_1_ of 0.735 (95% CI [0.663, 0.802]) and a PR-AUC of 0.820. For held-out participants, it achieved an *F*_1_ of 0.762 (95% CI [0.693, 0.820]) and a PR-AUC of 0.832 (95% CI [0.757, 0.890]), relative to a no-skill baseline of 0.52, and an area under the receiver operating characteristic curve of 0.82 (Figure 6). Applying a single tuned threshold increased *F*_1_ to 0.782, although this estimate is optimistic. When predictor selection was repeated inside every training fold, so that no held-out participant influenced the ranking, performance remained at an *F*_1_ of 0.728 and a PR-AUC of 0.804. Transfer to held-out participants therefore does not depend on the held-out participant influencing which predictors were selected.

**Table 5:** Main results for the predictive model, with the fatigued class as the positive class. The no-skill precision-recall baseline is about 0.52. Within rows include the 32 participants who met the within-participant criterion, and cross rows include all 40. Each tuned threshold was selected on the same out-of-fold predictions it is evaluated on, so the tuned rows are optimistic. The last row repeats predictor selection inside every fold. The 95% confidence intervals were obtained from 10,000 participant-level bootstrap resamples.

| Setting | Precision | Recall | *F*<sub>1</sub> | 95% CI | PR-AUC | 95% CI |
|---|---|---|---|---|---|---|
| Within, 0.50 threshold | .729 | .741 | .735 | [.663, .802] | .820 | [.742, .887] |
| Within, tuned threshold | .701 | .831 | .760 | [.703, .816] |  |  |
| Cross, 0.50 threshold | .734 | .791 | .762 | [.693, .820] | .832 | [.757, .890] |
| Cross, tuned threshold | .710 | .869 | .782 | [.720, .835] |  |  |
| Cross, in-fold selection | .710 | .748 | .728 | [.658, .791] | .804 | [.726, .869] |

**Figure 6:**
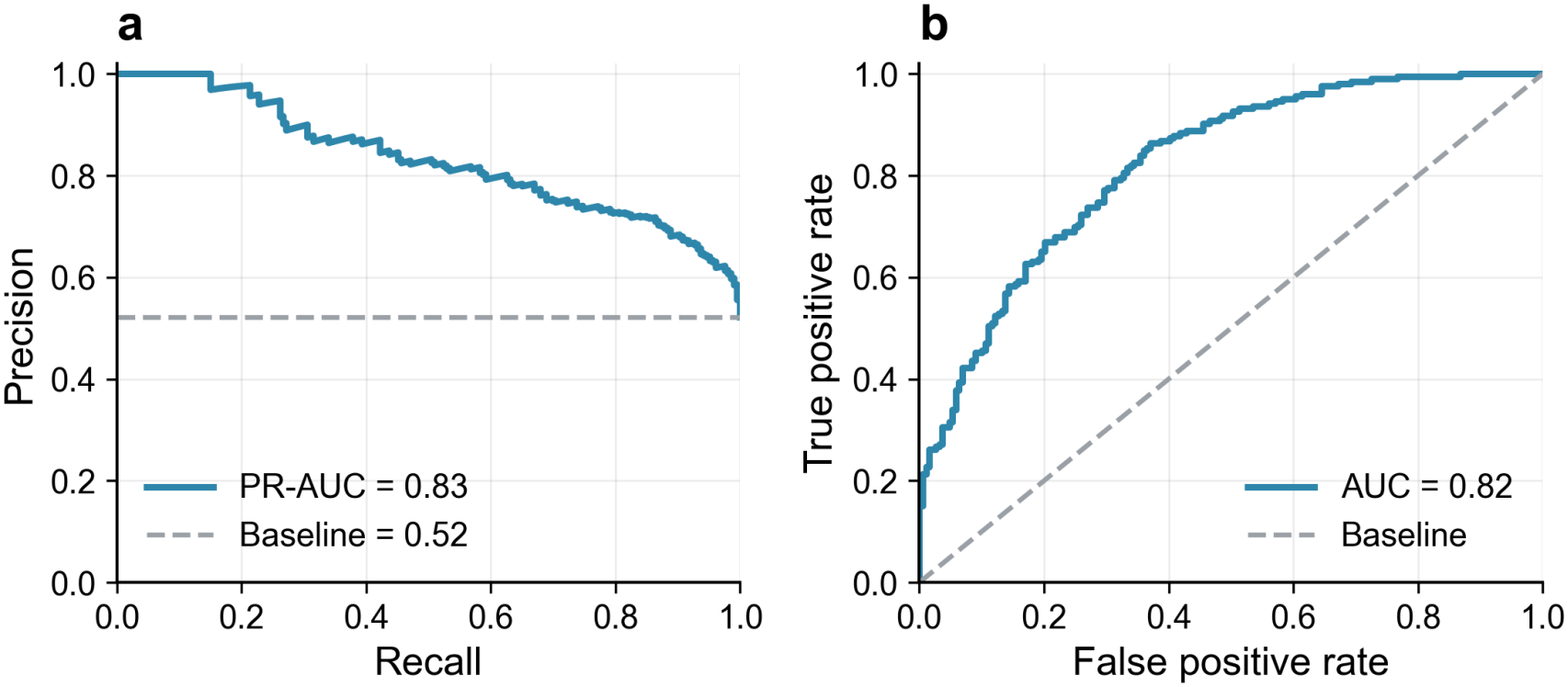
Cross-validation performance for held-out participants after unsupervised calibration on their complete session. (a) Precision-recall curve, with a PR-AUC of 0.83 (95% CI [0.76, 0.89]) for the stacked model. (b) Receiver operating characteristic curve, with an area of 0.82 (95% CI [0.74, 0.88]).

Transfer to held-out participants depended on the planned per-participant normalisation (Table 6). With per-participant normalisation, cross-participant performance stayed at the within-participant level, whereas with a single global normalisation the cross-participant *F*_1_ fell to 0.635, and raw predictors gave a similar 0.634. The drop without personalisation was therefore about 0.13 *F*_1_. Per-participant normalisation lowered the within-participant *F*_1_ by about 0.04 relative to global scaling, less than the 0.13 it recovered for held-out participants. In a paired comparison of per-participant classification accuracy across 36 participants with at least four categorised epochs, per-participant normalisation exceeded global normalisation, *W* = 92.5, *Z* = −2.31, *p* = 0.02, with a large rank-biserial effect size of *r* = 0.51, and exceeded no normalisation, *W* = 77.5, *Z* = −2.85, *p* = 0.003, *r* = 0.62.

**Table 6:** Predictor normalisation ablation. Within results use the two-head average and cross results use the stacked model, with 32 participants in the within columns. The *p* column reports the two-sided p value from a paired Wilcoxon signed-rank test of per-participant classification accuracy against the per-participant scheme, across 36 participants with at least four categorised epochs.

| Normalisation | Within *F*<sub>1</sub> | Within PR-AUC | Cross *F*<sub>1</sub> | Cross PR-AUC | *p* |
|---|---|---|---|---|---|
| Per-participant | .735 | .820 | .762 | .832 |  |
| Global | .772 | .832 | .635 | .645 | .020 |
| None | .747 | .799 | .634 | .648 | .003 |

Momentary behaviour carried most of the predictive information. Nine of the 25 selected predictors are personal characteristics rather than momentary behaviour, namely habitual keyboard use, daily computer hours, habitual bedtime and wake time, substance use, education, ethnic group, vision correction, and occupation (Table 7). Refitting the same model with only the 16 behavioural predictors reduced *F*_1_ from 0.762 to 0.754 and PR-AUC from 0.832 to 0.828. Keyboard-use frequency nevertheless ranked second among all predictors. Because both outcomes are defined relative to each participant’s own session, a stable characteristic cannot by itself separate a participant’s alert from fatigued periods, and a model of the nine characteristics alone performed at chance against the targeting-error measure (Section 3.4). The high ranks of these characteristics therefore suggest that they modulated how behaviour was weighted in the full model, rather than that they carried independent information about the momentary state.

**Table 7:** The 25 predictors selected by the mean absolute SHAP value of a gradient boosted regressor on the alertness index. Each metric is summarised over the trailing window. The Source column gives a reference for predictors established in prior work, marks task-specific interaction measures and engineered composites introduced here as “This work”, and labels demographic and habit items as trait covariates.

| # | Predictor | Group | \|SHAP\| | Source |
|---|---|---|---|---|
| 1 | Key-press duration mean | Keyboard | .049 | Epp et al. [20] |
| 2 | Keyboard-use frequency | Habit | .033 | Trait covariate |
| 3 | Head-pitch variation mean | Webcam | .018 | Ji et al. [34] |
| 4 | Space-key press duration SD | Keyboard | .016 | Epp et al. [20] |
| 5 | Blink count mean | Webcam | .016 | Caffier et al. [9] |
| 6 | Open-notes duration mean | Mouse | .015 | This work |
| 7 | Habitual bedtime | Sleep | .013 | Buysse et al. [8] |
| 8 | Double-click duration SD | Mouse | .013 | Pimenta et al. [62] |
| 9 | Substance use | Sleep | .013 | Trait covariate |
| 10 | Double-click distance mean | Mouse | .013 | This work |
| 11 | Head pitch by yaw variation | Webcam | .012 | This work |
| 12 | Drag-folder duration mean | Mouse | .011 | This work |
| 13 | Education level | Trait | .011 | Trait covariate |
| 14 | Habitual wake time | Sleep | .010 | Buysse et al. [8] |
| 15 | Blink to look-down ratio | Webcam | .009 | This work |
| 16 | Head-yaw variation mean | Webcam | .009 | Ji et al. [34] |
| 17 | Ethnic group | Trait | .009 | Trait covariate |
| 18 | Open-file-manager duration mean | Mouse | .009 | This work |
| 19 | Double-click movement mean | Mouse | .008 | This work |
| 20 | Vision correction | Context | .008 | Trait covariate |
| 21 | Look-down count mean | Webcam | .008 | Ji et al. [34] |
| 22 | Daily computer hours | Habit | .008 | Trait covariate |
| 23 | Close-window click duration mean | Mouse | .008 | This work |
| 24 | Occupation | Trait | .008 | Trait covariate |
| 25 | Folder-navigation speed SD | Mouse | .007 | This work |

### 3.4. Behavioural markers of alertness and task performance (H4)

Keyboard timing, head pose and blinking, and the durations of application-level pointing operations were the most reliable behavioural predictors of alertness. Table 7 lists the 25 predictors selected by the procedure in Section 2.5.1. When the selection was repeated inside each of the 40 cross-validation folds, keyboard timing, head pose, blinking, and task-specific mouse measures were selected consistently (Supplementary Section S4).

The selected predictors form a coherent behavioural account. Keyboard timing leads, with longer and more variable key-press and space-key durations accompanying lower values of the alertness index, consistent with the motor slowing reported in earlier keyboard studies [62, 75]. Webcam cues are the next strongest group, with head-pitch variation, blink count, and look-down behaviour echoing established ocular and head markers of drowsiness [9, 32]. Mouse task dynamics from double-click and folder interactions contribute, and a few stable traits supply person-level context.

Correlating each predictor with its own attribution over the categorised epochs shows that longer key-press durations, greater head-pitch variation, more variable folder-navigation speed, more frequent blinking and looking down, and less precise double-clicking all push the model towards the fatigued class. Four task durations run in the opposite direction, since longer drag-folder, open-notes, open-file-manager, and close-window durations accompany higher alertness. This is consistent with a speed-accuracy trade-off in which alert users spend longer on precise pointing operations, rather than contradicting the motor-slowing account. Figure 7 shows these associations directly. Key-press duration and head-pitch variation fell steadily from the least to the most alert quintile of each participant’s session, whereas open-notes and drag-folder durations rose. Epochs categorised as fatigued and alert lay at the corresponding ends of each profile.

**Figure 7:**
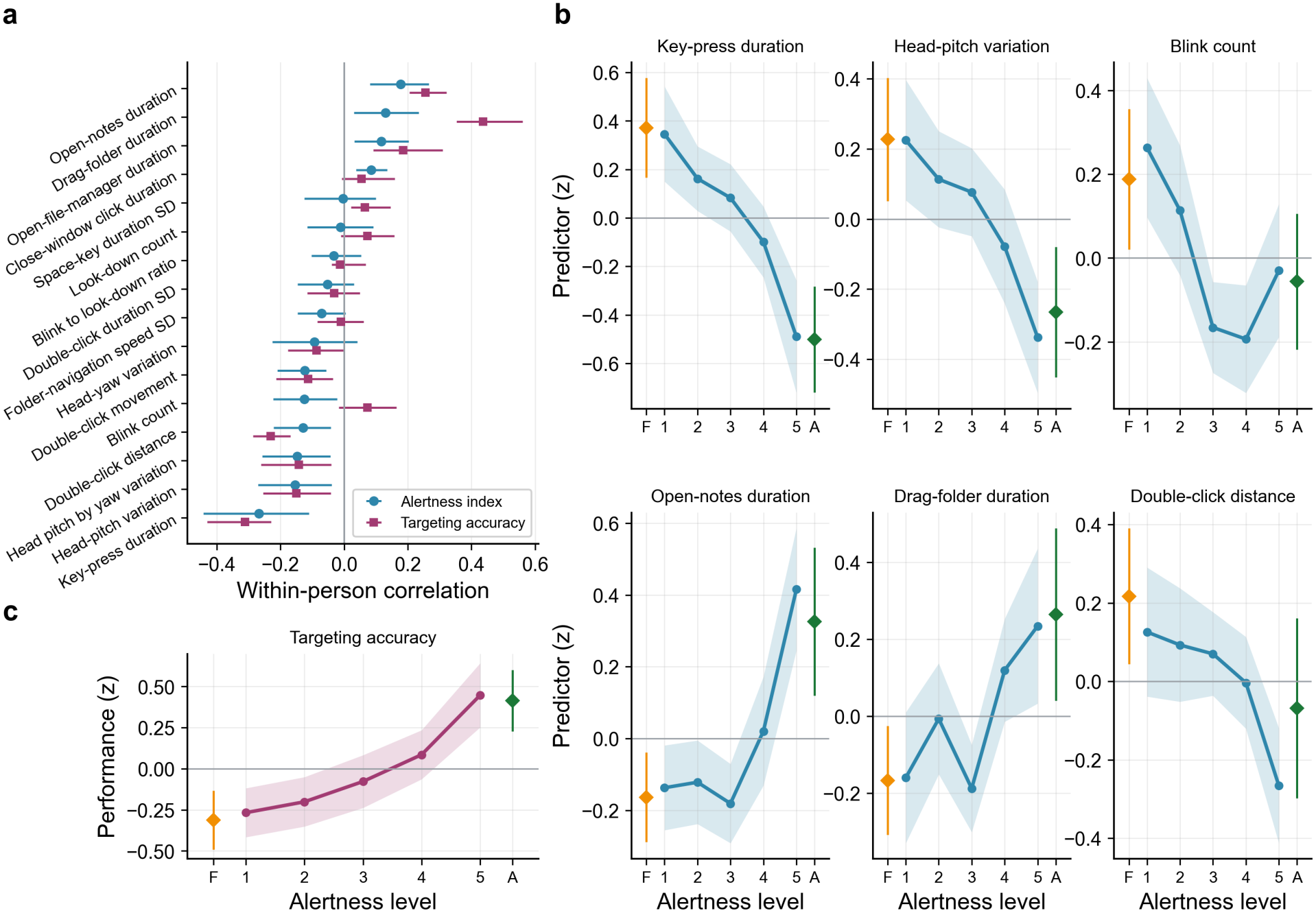
Association of interaction behaviour and targeting accuracy with alertness. (a) Within-person correlations of the 16 selected behavioural predictors with the alertness index and with targeting accuracy, with 95% participant-bootstrap intervals from 2000 resamples. Targeting accuracy is targeting error with its sign reversed, so that higher values indicate more precise targeting. (b) Six predictors, standardised within participant, across within-participant quintiles of the alertness index from least alert (1) to most alert (5), with 95% confidence bands across participants. (c) Targeting accuracy, standardised within participant, across the same alertness levels. Diamonds in (b) and (c) show the mean over epochs categorised as fatigued (F) and alert (A).

The model’s estimates of alertness also related to task performance. Targeting error, the distance between a dropped item and its target, was excluded from model development, but it is not fully independent of the predictors, as it arises from the same mouse operations and task conditions within the same experimental session. On the categorised epochs, the cross-participant predictions agreed with the targeting-error category at an *F*_1_ of 0.748, 95% CI [0.679, 0.809], with an area under the receiver operating characteristic curve of 0.782, 95% CI [0.716, 0.843], and *κ* = 0.48. The behavioural-only model reached a similar area of 0.784, whereas a model using the nine personal characteristics alone performed at chance, with an area of 0.490 and *κ* = −0.04.

Targeting error was also related to alertness non-linearly. Targeting error decreased as alertness increased, *b* = −0.273, *z* = −8.54, *p < .*001. Adding a quadratic term improved the fit, *χ*^2^(1) = 12.23, *p < .*001, with a negative quadratic coefficient, *b* = −0.087, *z* = −3.51, *p < .*001. The relation was therefore concave, with its turning point 1.5 standard deviations below each participant’s mean alertness, where few epochs were observed. Expressed as targeting accuracy, performance therefore increased with alertness, and more steeply at higher alertness levels (Figure 7c).

Several associations also appear in users’ raw task behaviour. Eleven of the 16 behavioural predictors were associated with targeting error within person after Benjamini–Hochberg adjustment, although for blink and look-down counts the bootstrap intervals included zero. Expressed as targeting accuracy, the within-person correlations of the 16 predictors closely matched their descriptive within-person correlations with the alertness index, *r* = 0.890 across predictors (Figure 7a). Predictors associated with lower alertness were therefore also associated with lower targeting accuracy. Blink count was the main exception. More frequent blinking accompanied lower alertness, but its association with accuracy was small.

### 3.5. Robustness and exploratory analyses

The physiological voter retained epochs that agreed more closely with the held-out performance measure. On the categorised epochs, per-participant median splits of the unsmoothed subjective composite and of targeting error agreed at a kappa of 0.36, or 68%, whereas on the uncategorised epochs they agreed at only a kappa of 0.15, or 57%. Evaluated against the median split of the subjective composite, the model reached 0.681 *F*_1_ on categorised epochs but 0.522 *F*_1_ on uncategorised epochs, near the no-skill level. These results are consistent with the uncategorised epochs carrying less concordant evidence, but they do not establish whether this reflects the uncertainty over alertness states themselves or the limits of the measures and the model. The gain of the two-voter rule over the conventional self-report category was modest, at 0.028 *F*_1_ within participants and 0.052 across participants, with each model scored against its own categories. Varying the percentile cut that defines the voters mainly traded coverage against the separation of the categorised epochs (Supplementary Section S2).

Time on task alone, measured from the first questionnaire of the session, predicted the alertness category with an area under the receiver operating characteristic curve of 0.82, 95% CI [0.73, 0.90], similar to the 0.82 of the behavioural model. It predicted the targeting-error category at 0.85, 95% CI [0.79, 0.91], against 0.78 for the model.

Alertness was classified less accurately for participants whose alertness fluctuated than for those whose alertness declined gradually. The pooled *F*_1_ was 0.808 for gradual-decline participants and 0.596 for fluctuating participants. Among the 27 gradual-decline and nine fluctuating participants with at least four categorised epochs including both classes, median *F*_1_ scores were 0.833 and 0.667, respectively, *U* = 183.0, *p* = .026, *q* = .034, with a Cliff’s delta of 0.506. Across participants, *F*_1_ decreased as trajectory volatility increased, *ρ* = −0.459, *p* = .005, *q* = .010. Direct detection of transitions was limited for both types, with transition *F*_1_ scores of 0.269 and 0.304, so the model tracked the current alertness level more reliably than the timing of individual changes. The two types did not differ reliably in their typical behaviour, and adding the trajectory type as a predictor changed performance little (Supplementary Section S6).

## 4. Discussion

This study asked whether declining alertness during prolonged computer work can be detected from ordinary interaction behaviour. Relying only on keyboard, mouse, and webcam behaviour and a few personal characteristics, the model distinguished relatively fatigued from alert periods in participants whose data had not been used to develop it. The area under the receiver operating characteristic curve was 0.82, where 0.5 is chance. The behaviours that accompanied lower alertness also accompanied less precise dragging of items to their targets. The four hypotheses were largely supported. Two findings qualify this picture. Pointing became faster rather than slower as alertness fell, and time on task alone predicted the alertness categories as well as behaviour did.

The results support H1 for the administered questionnaire, and they indicate that the measures did not capture a single unified state. Workload-related and arousal-related ratings formed distinguishable components. A physiological index combining brain, heart, and breathing measures agreed with self-reported sleepiness even after the shared decline over the session was removed, but not with workload. This pattern is consistent with the proposed distinction between arousal-related readiness, which sets the processing capacity available for the task [38], and workload as the experienced cost of maintaining engagement [29]. The agreement was modest, and the different significance levels do not establish a difference between the two associations. The self-reports were dominated by perceived workload, the demand, effort, and strain of the tasks, whereas a single item captured sleepiness. This imbalance reflects the composition of the questionnaire rather than participants’ state. Because people monitor their own sleepiness imperfectly [76, 19], aligning self-report and physiology combines complementary information, at the cost of leaving more than half of the observations uncategorised. Requiring alignment mainly withheld a category rather than reversing the self-reported class. The findings are also consistent with the possibility that sustained workload governs how quickly capacity is depleted, in line with resource accounts of the vigilance decrement [78].

The results support H2. Alertness declined most rapidly during approximately the first hour and then levelled off, which is compatible with an early vigilance decrement followed by stabilisation [50, 78] and with an asymptotic homeostatic process [6, 7]. Differences between people were larger than this average change, so a single group-level curve misdescribes most people, and models of alertness should treat the individual trajectory as a person-level characteristic. Most participants declined gradually, whereas nearly a third fluctuated without a net trend. These two patterns summarise the variation rather than identifying distinct groups of people. They differed mainly in perceived workload, which rose steadily with gradual decline but not with fluctuation, whereas sleepiness rose similarly in both. Participants whose alertness fluctuated may therefore have withdrawn and reinstated effort as its costs and benefits shifted [29, 5]. Circadian phase may also contribute, but habitual sleep timing was only weakly related to the decline. The shape of these trajectories may also depend on the tasks and session structure of this study.

The results support H3. Behaviour identified relatively fatigued periods about as well in held-out participants as within participants, provided that each person’s behaviour was first expressed relative to their own typical behaviour. Without this step, performance for held-out participants dropped markedly. Much of the variability between people therefore lies in their baseline style of interaction rather than in how alertness changes it. Together with the large individual differences in alertness trajectories (Figure 5a), this implies that a tool that detects a computer user’s alertness is likely to need a calibration stage for each user, in which the user’s typical behaviour is observed before their state is estimated. Here, this calibration used each participant’s complete session. Calibration to each user addresses a recurring difficulty of earlier behavioural studies, whose models failed for people outside the training data [44]. Personal characteristics such as habitual keyboard use ranked highly in the model but added little beyond behaviour, which suggests that they adjust how behaviour is weighted rather than indicating the momentary state themselves. Prediction was weaker for participants whose alertness fluctuated and became weaker as alertness became more volatile across all participants, so frequent changes appear harder to recognise than gradual ones. The smaller number of fluctuating participants and epochs may also contribute.

Whether this level of prediction is useful in practice depends on three constraints. The alertness categories covered fewer than half of the observations, the model tracked how alert a person was more reliably than the moment at which their state changed, and time on task alone predicted the alertness category as well as behaviour did and the targeting-error category more closely (Section 3.5). Time on task was a principal driver of alertness in this study, which is common in vigilance research [78], and the workload-depletion account describes one possible route for this effect. Whether behaviour carries information beyond time on task could therefore not be established in this design. Outside the laboratory, breaks, task switches, and prior work leave no continuous measure of time on task, so an estimate of alertness needs to rely on observable signals such as interaction behaviour. The present model is therefore best regarded as an indicator of sustained changes in a user’s alertness rather than a moment-to-moment monitor.

The results largely support H4. Participants dragged items to their targets more precisely when they were more alert. Because self-reported alertness combines workload and sleepiness, this relation does not test the Yerkes-Dodson account, which predicts the best performance at an intermediate level of arousal [82]. Effort regulation, in which people maintain performance through additional effort or lower their goals as effort becomes costly, offers a plausible interpretation [29, 5]. Three behavioural patterns accompanied lower alertness. As expected, key presses lengthened, as between the start and the end of a working day [62], indicating slower simple motor acts. Head pitch varied more and blinking increased, echoing established drowsiness markers [34, 9, 32] that ordinary webcam video captures, although blinking rose mainly at the least alert levels and related only weakly to dragging precision, so it is less sensitive to the early onset of arousal changes. Contrary to the expected slowing, pointing became faster but less precise, as opening and dragging operations took longer and double-click distance was smaller when participants were more alert and precise, consistent with a speed-accuracy trade-off [21]. Several of these measures describe how users perform concrete application-level operations. Nine of the 16 selected behavioural predictors, seven task-specific mouse measures and two engineered webcam composites, were not used in the studies reviewed in Table 1. These predictor groups agree with a companion analysis of the same dataset [84], and they describe correlational patterns within participants.

Feedback could make alertness decline more visible to users, who may underestimate their own decrease of alertness and performance accuracy [76, 19], for example by suggesting breaks early in a session, when alertness changed fastest, or by asking for confirmation before precise or irreversible actions when alertness is low. A deployed system could reserve interventions for confident predictions and would need adaptive calibration, because per-user normalisation requires a representative observation period.

Several limitations bound these conclusions. Processing capacity was not measured, so support for the framework rests on questionnaire structure and concurrent associations, and the protocol may have limited arousal variation. Complete-case filtering discarded 12.1% of epochs, mostly windows in which slower progress or pauses left a task outside the window, which may over-represent more engaged performance. With 40 participants and 395 categorised epochs, the cross-participant estimates indicate transfer in this setting rather than population-level performance. The targeting criterion shares mouse operations with the predictors and is not a dedicated vigilance test, and practice or habituation may contribute to behavioural change within a single session. Future work should test the approach in larger samples with everyday tasks, sessions spread across the day, repeated sessions, and adaptive calibration, and should examine applications for people who find it difficult to sustain focus with appropriate consent and ethical oversight.

## 5. Conclusion

Declining alertness can eventually impair performance, yet during everyday computer work errors are observed only after they occur and are difficult to score without knowing what the user intends. This study characterised alertness through arousal-related readiness and experienced workload, and combined self-report with a physiological index of arousal to identify each participant’s relatively alert and fatigued periods. The physiological index tracked self-reported sleepiness beyond the effect of time on task. Alertness declined mostly during the first hour and its trajectories differed markedly between people. A per-user normalised model used interaction behaviour, including task-specific measures, and personal characteristics, without physiological sensors. It distinguished fatigued from alert periods in participants whose data were not used to develop it, with an area under the receiver operating characteristic curve of 0.82. Its estimates also related to how precisely participants dragged items to their targets. With appropriate safeguards, such estimates could support users when their alertness declines, for example by prompting a break or asking for confirmation before irreversible actions.

## Data and code availability

The SENSE-42 dataset analysed in this study [83] is described in Zhang et al. [85] and is available through Zenodo following an approved access request at doi:10.5281/zenodo.20328099. The experimental software and code used to generate, process, and validate the dataset are archived at doi:10.5281/zenodo.20473861 and available from the HCI-SENSE-42 GitHub repository. Analysis code specific to the present prediction study is available from the authors.

## CRediT authorship contribution statement

Sai Zhang: Conceptualization, Methodology, Software, Formal analysis, Investigation, Data curation, Visualization, Project administration, Writing – original draft, Writing – review & editing. Xinyu Bai: Software, Formal analysis, Validation, Writing – review & editing. Frederike Beyer: Supervision, Writing – review & editing. Valdas Noreika: Conceptualization, Supervision, Writing – review & editing.

## Declaration of generative AI and AI-assisted technologies in the manuscript preparation process

During the preparation of this work the authors used Claude to check the consistency of the manuscript, to edit its language, and to write part of the analysis and figure code. After using this tool, the authors reviewed and edited the content as needed and take full responsibility for the content of the published article.

## Supporting information

Supplementary Sections

## Acknowledgements

We thank the participants for taking part in the study.

