## Supplementary Sections for "Alertness Prediction from Interaction Behaviour During Prolonged Computer Use"

### Supplementary material for “Alertness Prediction from Interaction Behaviour During Prolonged Computer Use”


#### S1. Construction of the self-report composite

Retaining attentiveness would have changed the composite little. A seven-item composite correlated with the six-item composite at $r = .97$, and its correspondence with the physiological arousal index rose only from $r = .32$ to $r = .33$, although adding attentiveness raised the correlation between the composite and the arousal component from $r = .54$ to $r = .69$.

Because the composite contains a single sleepiness item, we examined whether weighting it more heavily would improve its representation. A five-fold weight shifted the composite towards the arousal component, from $r = .54$ to $r = .67$, but reduced its correspondence with the workload component from $r = .81$ to $r = .43$, while its correspondence with the physiological arousal index changed little, from $r = .32$ to at most $r = .34$. Re-weighting therefore trades one dimension for the other, and the unit-weighted composite was retained.

#### S2. Sensitivity to the construction of the alertness categories

Table S1 varies the percentile cut that defines the voters. From the .40 and .60 cut onwards, tighter cuts reduced coverage, and classification performance on the categorised epochs rose up to the .25 and .75 cut, because those epochs are more separated. The median cut categorised fewer epochs than the .40 and .60 cut, because without a middle band each voter indicates a class for nearly every epoch, so only epochs on which the voters agreed were categorised. Measured against a per-participant median split of the unsmoothed subjective composite that categorises every epoch, the $F_1$ is stable between 0.57 and 0.61 across all cuts, so the choice of cut mainly trades coverage against the difficulty of the categorised epochs rather than changing what the model can do. The 0.33 and 0.66 cut keeps about 44% of epochs and gives the highest $F_1$ against the median split.

| Cut | Coverage | $n$ | Cross $F_1$ | Cross PR-AUC | Median-split $F_1$ |
| --- | --- | --- | --- | --- | --- |
| .50, .50 | 38.5% | 348 | .675 | .749 | .567 |
| .40, .60 | 46.6% | 421 | .731 | .796 | .595 |
| .33, .66 | 43.7% | 395 | .762 | .832 | .612 |
| .25, .75 | 36.3% | 328 | .775 | .848 | .599 |
| .20, .80 | 27.1% | 245 | .755 | .841 | .589 |

Table S1: Coverage and cross-participant performance as the percentile cut varies. The two cross columns score the model against its own alertness categories. The median-split column scores it against a fixed per-participant median split of the unsmoothed subjective composite that categorises every epoch, comparable across cuts.

The construction of the physiological index affected prediction in the same direction. Reversing the four standard-deviation measures, or additionally weighting the three modalities equally, lowered cross-participant $F_1$ from 0.762 to 0.735 and 0.725.

#### S3. Candidate predictors

| Predictor | Summaries | Selected |
| --- | --- | --- |
| *Keyboard and mouse interaction (78)* | | |
| keyboard_pressed_duration | mean, SD | mean |
| keyboard_shadow_typing_duration | mean, SD | |
| keyboard_shadow_typing_efficiency | mean, SD | |
| keyboard_shadow_typing_error | mean, SD | |
| keyboard_side_by_side_typing_duration | mean, SD | |
| keyboard_side_by_side_typing_efficiency | mean, SD | |
| keyboard_side_by_side_typing_error | mean, SD | |
| keyboard_space_key_pressed_duration | mean, SD | SD |
| keyboard_space_key_typing_duration | mean, SD | |
| keyboard_typing_speed | mean, SD | |
| mouse_close_to_toolbar_navigation_speed | mean, SD | |
| mouse_close_window_clicking_duration | mean, SD | mean |
| mouse_close_window_duration | mean, SD | |
| mouse_close_window_unintended_clicks | mean, SD | |
| mouse_confirm_dialog_duration | mean, SD | |
| mouse_confirm_dialog_unintended_clicks | mean, SD | |
| mouse_double_click_distance | mean, SD | mean |
| mouse_double_click_duration | mean, SD | SD |
| mouse_double_click_movement | mean, SD | mean |
| mouse_drag_folder_duration | mean, SD | mean |
| mouse_folder_navigation_speed | mean, SD | SD |
| mouse_grouped_selection_duration | mean, SD | |
| mouse_notification_duration | mean, SD | |

*continued on next page*

| Predictor | Summaries | Selected |
| --- | --- | --- |
| mouse_open_browser_duration | mean, SD | |
| mouse_open_browser_unintended_clicks | mean, SD | |
| mouse_open_file_manager_duration | mean, SD | mean |
| mouse_open_file_manager_unintended_clicks | mean, SD | |
| mouse_open_folder_clicking_duration | mean, SD | |
| mouse_open_folder_duration | mean, SD | |
| mouse_open_folder_unintended_clicks | mean, SD | |
| mouse_open_notes_duration | mean, SD | mean |
| mouse_open_notes_unintended_clicks | mean, SD | |
| mouse_open_notification_unintended_clicks | mean, SD | |
| mouse_open_trash_bin_duration | mean, SD | |
| mouse_open_trash_bin_unintended_clicks | mean, SD | |
| mouse_selection_coverage | mean, SD | |
| mouse_taskbar_navigation_efficiency | mean, SD | |
| mouse_toolbar_navigation_efficiency | mean, SD | |
| mouse_toolbar_navigation_speed | mean, SD | |
| *Webcam behaviour (7)* | | |
| blink_times | mean | mean |
| head_pitch_variation | mean | mean |
| head_pose_movement | mean | |
| head_pose_variation | mean | |
| head_roll_variation | mean | |
| head_yaw_variation | mean | mean |
| look_down_times | mean | mean |
| *Sleep and sleepiness traits (25)* | | |
| do_you_consume_any_substances_that_could_affect_alertness_eg_caffeine_alcohol_medications_etc | – | ✓ |
| do_you_have_any_known_sleep_disorders_or_difficulties_fallingstaying_asleep | – | |
| ess_1_situation_dozing_while_sitting_and_reading | – | |
| ess_2_situation_dozing_while_watching_tv | – | |
| ess_3_situation_dozing_while_sitting_inactive_in_a_public_place | – | |
| ess_4_situation_dozing_while_as_a_passenger_in_a_car_for_an_hour_without_a_break | – | |
| ess_5_situation_dozing_while_lying_down_to_rest_in_the_afternoon_when_circumstances_permit | – | |
| ess_6_situation_dozing_while_sitting_and_talking_to_someone | – | |
| ess_7_situation_dozing_while_sitting_quitely_after_a_lunch_without_alcohol | – | |
| ess_8_situation_dozing_while_in_a_car_while_stopped_for_a_few_minutes_in_the_traffic | – | |
| ess_total | – | |
| psqi_10_do_you_have_a_bed_partner_or_room_mate | – | |
| psqi_1_what_time_have_you_usually_gone_to_bed_at_night | – | ✓ |
| psqi_2_how_long_has_it_usually_taken_you_to_fall_asleep_each_night | – | |
| psqi_3_what_time_have_you_usually_gotten_up_in_the_morning | – | ✓ |

*continued on next page*

| Predictor | Summaries | Selected |
| --- | --- | --- |
| psqi_4_how_many_hours_of_actual_sleep_did_you_get_at_night | – | |
| psqi_51_how_often_have_you_had_trouble_sleeping_because_not_during_the_past_month | – | |
| psqi_52_how_often_have_you_had_trouble_sleeping_because_less_than_once_a_week | – | |
| psqi_53_how_often_have_you_had_trouble_sleeping_because_once_or_twice_a_week | – | |
| psqi_54_how_often_have_you_had_trouble_sleeping_because_three_or_more_times_a_week | – | |
| psqi_6_how_often_have_you_taken_medicine_to_help_you_sleep | – | |
| psqi_7_how_often_have_you_had_trouble_staying_awake_while_driving_eating_meals_or_engaging_in_social_activity | – | |
| psqi_8_how_much_of_a_problem_has_it_been_for_you_to_keep_up_enough_enthusiasm_to_get_things_done | – | |
| psqi_9_how_would_you_rate_your_sleep_quality_overall | – | |
| sleep_patterns_on_average_how_many_hours_of_sleep_do_you_get_per_night | – | |
| *Computer-use habits (8)* | | |
| computer_usage_on_average_how_many_hours_per_day_do_you_spend_using_a_computer | – | ✓ |
| how_comfortable_are_you_with_using_computers | – | |
| how_frequently_do_you_use_a_keyboard_for_computer_related_tasks | – | ✓ |
| primary_reason_for_computer_use_select_all_that_apply | – | |
| what_operating_systems_do_you_use_most_frequently_select_all_that_apply | – | |
| which_forms_of_computer_are_you_most_familiar_with_select_all_that_apply | – | |
| which_input_devices_are_you_most_familiar_with_select_all_that_apply | – | |
| which_keyboard_layouts_do_you_use_most_frequently_for_english_select_all_that_apply | – | |
| *Demographics and traits (6)* | | |
| age | – | |
| education_level | – | ✓ |
| ethnic_group | – | ✓ |
| gender | – | |
| occupation | – | ✓ |
| which_languages_are_you_comfortable_using_select_all_that_apply | – | |
| *Context and engagement (6)* | | |
| do_you_wear_corrective_lenses_glassescontact_lenses_or_have_any_vision_impairments | – | ✓ |
| handedness | – | |
| have_you_ever_been_diagnosed_with_any_neurological_or_psychiatric_conditions | – | |
| outside_temperature | – | |
| testing_order | – | |
| testing_time | – | |
| *Engineered behavioural (4)* | | |
| eng_blink_per_lookdown | – | ✓ |

*continued on next page*

| Predictor | Summaries | Selected |
|---|---|---|
| `eng_blink_plus_lookdown` | – | |
| `eng_head_pitch_yaw_var_combo` | – | ✓ |
| `eng_head_total_movement` | – | |

Table S2: All 134 candidate predictors, grouped as in Table 3 of the main text. Names are the variable names in the analysis code. For behavioural measures, the window mean and standard deviation (SD) of the same measure share a row and count as separate predictors. Variable names ending in `_var` hold the window standard deviation, not the variance. The last column marks the 25 predictors selected for the model.

#### S4. Fold-wise stability of behavioural predictor selection

Selection stability was evaluated by repeating SHAP selection using only the training participants in each of the 40 leave-one-participant-out folds. The analysis selected 16 behavioural predictors per fold. It did not evaluate the trait and demographic covariates reported in Table 7 of the main text. Seven predictors were selected in all 40 folds and 13 were selected in at least 32 folds. Keyboard timing, head pose, blinking, and task-specific mouse measures therefore contributed consistently across left-out participants. The analysis supports these predictor groups but does not establish a fixed ordering of all predictors in Table 7 of the main text.

| Predictor | Selected folds | Median rank |
|---|---:|---:|
| Key-press duration mean | 40 | 1 |
| Head-pitch variation mean | 40 | 2 |
| Space-key press duration SD | 40 | 3 |
| Open-notes duration mean | 40 | 4 |
| Blink count mean | 40 | 5 |
| Double-click distance mean | 40 | 9 |
| Head-yaw variation mean | 40 | 10 |
| Mouse selection coverage mean | 39 | 10 |
| Double-click duration SD | 38 | 8 |
| Look-down count mean | 38 | 11 |
| Head pitch by yaw variation | 36 | 9 |
| Blink to look-down ratio | 34 | 12 |
| Open-folder unintended clicks mean | 32 | 11 |
| Folder-navigation speed SD | 29 | 14 |
| Shadow-typing efficiency mean | 26 | 15 |

Table S3: The 15 most stable behavioural predictors under fold-wise SHAP selection. Selected folds gives the number of leave-one-participant-out folds in which the predictor entered the 16-predictor behavioural model. Median rank was calculated across all 40 folds.

#### S5. Trajectories of the component measures

Figure S1 shows the sources of the alertness composite separately for the two trajectory types. The physiological arousal index is available for the 903 complete-case epochs and was matched to the questionnaire series by questionnaire time.

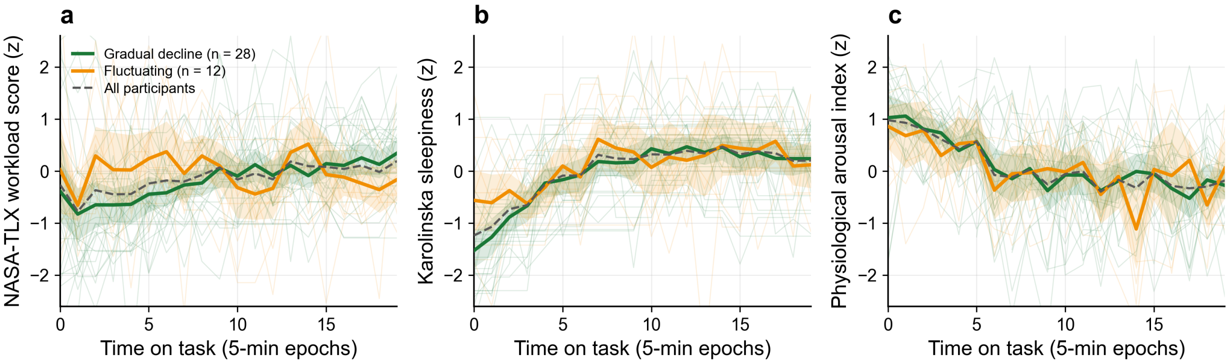


Figure S1: Trajectories of the component measures by trajectory type over the first 20 self-report epochs. (a) NASA Task Load Index workload score, where higher values indicate greater load. (b) Karolinska sleepiness rating, where higher values indicate greater sleepiness. (c) Physiological arousal index, where higher values indicate higher arousal. Each measure is standardised within participant. Thin lines show individual participants, bold lines show type means with 95% confidence bands, and the dashed line gives the mean across all participants.

#### S6. Prediction across trajectory types

The median within-person Spearman correlation between the predicted probability of the alert class and the alertness index was 0.662 for the gradual-decline type and 0.387 for the fluctuating type. This descriptive difference was not supported by Welch's test after Fisher's $z$ transformation, $t = 1.90$, $p = .079$, $q = .079$. $F_1$ also decreased as the number of state transitions increased, $\rho = -0.458$, $p = .005$, $q = .010$.

No reliable difference between the types was found in their typical behaviour. No participant-level mean of the 16 selected behavioural predictors differed between the types after Benjamini–Hochberg adjustment, although with 28 and 12 participants this comparison cannot establish that the types behave alike. The nine selected personal covariates were not compared between the types. No reliable difference was found in the coupling between behaviour and alertness either. Among the within-person correlations of the 16 behavioural predictors with the alertness index, the largest difference concerned key-press duration, which tracked alertness in the gradual-decline type, median $\rho = -0.57$, but not in the fluctuating type, median $\rho = 0.04$, $p = .004$, $q = .058$.

Adding the trajectory type as a predictor changed cross-participant performance little, from $F_1 = 0.762$ to 0.766 and from PR-AUC = 0.832 to 0.833. The type is derived from each participant's complete self-report series, so it would not be available to a deployed system at prediction time. The small gain suggests that type membership adds little information beyond the selected predictors.
